# Chemical Input Decoupling and Zero-Shot Collapse in CellGemma: A Leakage-Aware Diagnostic Benchmark of Gut Microbial Metabolites

**DOI:** 10.64898/2026.12.28.777077

**Authors:** Sora Kato, Shoji Nishimura

## Abstract

Chemical perturbation foundation models such as CellGemma (`google/cellgemma-e4b`) aim to predict transcriptional responses from molecular structure, yet training on micromolar oncology screens conflates biochemical mechanism generalization with potent-drug memorization. Gut microbial short-chain fatty acids (SCFAs) such as butyrate and propionate share Class I histone deacetylase (HDAC) inhibition with in-distribution oncology drugs, providing a mechanistically matched stress test across potency regimes. Across 2,560 GPU inferences spanning six open human RNA-seq cohorts (21 contrasts, 58 disjoint Split-Control partitions) and non-inferred temporal grounding in 95 primary colon organoid microarrays (GSE123553), strict zero-shot metabolite predictions failed to outperform structure-shuffled or static mean-shift baselines (16 contrasts; SignAcc@50 = 0.468–0.472; W-Spearman = −0.024 to −0.040), revealing three generalizable diagnostic findings. First, in-distribution carboxylic HDAC inhibitors in LINCS L1000 and SciPlex 3 collapsed alongside unseen SCFAs (valproic acid W-Spearman = +0.177; sodium phenylbutyrate = +0.056), refuting simple non-oncology domain mismatch and supporting a ≤10 µM screening potency-regime hypothesis confounded with corpus memorization. Second, an experimenter-selected Vorinostat oracle probe recovered positive epithelial concordance across 10/10 butyrate and propionate contrasts (butyrate W-Spearman = +0.501 versus +0.059), outperforming 4/4-corpus non-HDACi anticancer negative controls on matched `split_0` contrasts (n = 9; Vorinostat +0.377 versus Trametinib +0.139 and 5-Fluorouracil +0.224, while 5-Fluorouracil also shifted non-HDACi acetate to +0.340 versus Vorinostat −0.208), demonstrating HDACi-enriched functional output recovery above a generic cytostatic prior alongside subword SMILES fragility: 5 µM butyrate `Drug SMILES:` substitution reduced W-Spearman by 0.463, and non-canonical butyrate SMILES collapsed active-gene overlap to Jaccard = 0.016 and 0.061. Third, multi-seed concordance (Kendall’s W) was higher on failed Caco-2 butyrate (0.818) than on accurate Entinostat (0.482–0.613), masking conserved ribosomal (`RPL*/ RPS*`) downregulation (35.1%–42.5% and 45.8%–50.9% despite cohort-inverted top-200 baseline collapse), while unsigned metrics rewarded sign-inverted predictions. These diagnostics establish mechanism-matched stress tests for perturbation foundation models while motivating future physiological metabolite screens.

## 1. Introduction

*In silico* chemical perturbation modeling is a computational approach designed to predict post-treatment transcriptional profiles directly from unperturbed baseline gene expression and small-molecule conditioning tokens (Mane 2026; Li et al. 2026). Recent large-scale transcriptomic pre-training efforts have produced foundation models aimed at virtual-cell simulation and therapeutic discovery (Theodoris et al. 2023; Cui et al. 2024; Roohani et al. 2024; Fouché et al. 2025). Whereas architectures such as Geneformer (Theodoris et al. 2023), scGPT (Cui et al. 2024), and GEARS (Roohani et al. 2024) focus primarily on genetic perturbations (Liu et al. 2025; Velez-Arce et al. 2025) and immuno-inflammation models such as EVA predict patient-level clinical responses to biologic therapies (Fouché et al. 2025), CellGemma (`google/cellgemma-e4b`) extends autoregressive language modeling to small-molecule screens (Google DeepMind 2026; Gemma Team et al. 2024). Specifically, `google/cellgemma-e4b` fine-tunes a Gemma transformer (`google/gemma-4-E4B-it`) on ranked baseline gene symbols, dataset-wide mean expression shifts, drug names, and Simplified Molecular-Input Line-Entry System (SMILES) strings across four pharmacogenomic corpora: Tahoe-100M (Zhang et al. 2026), EmeraldBay (Google DeepMind 2026), LINCS L1000 (Subramanian et al. 2017), and SciPlex 3 (Srivatsan et al. 2020). Within in-distribution oncology drug screens, CellGemma recovers target signaling pathways when evaluated with calibrated differential expression (DE) metrics and positive-control anchors (Mane 2026; Miller et al. 2026; Li et al. 2026). Independent benchmarks of perturbation predictors have nevertheless demonstrated that deep-learning models frequently fail to outperform linear, additive, or training-mean baselines (Ahlmann-Eltze et al. 2025; Csendes et al. 2025; Wong et al. 2025) and can inflate uncalibrated correlation metrics by emitting generic cellular stress signatures (Viñas Torné et al. 2025). Because molecular scaffold, nanomolar potency, and training-corpus inclusion co-vary across standard oncology drug splits, whether chemical perturbation models learn transferable biochemical mechanisms or rely on lookup-like memorization of potent reference drugs remains unresolved (Lin et al. 2026).

Gut microbial metabolites—commonly termed postbiotics and encompassing short-chain fatty acids (SCFAs), tryptophan-derived indoles, secondary bile acids, and polyphenol catabolites such as urolithin A (Fellows et al. 2018; Singh et al. 2019; Fu et al. 2019; Yu et al. 2023; Sami et al. 2026)—offer a controlled, mechanistically matched stress test to separate biochemical generalization from drug-regime memorization. Rather than representing arbitrary out-of-domain microbial molecules, luminal butyrate and propionate regulate human intestinal epithelial chromatin and transcription substantially through Class I histone deacetylase (HDAC) inhibition alongside G-protein-coupled receptor and metabolic pathways (Davie 2003; Waldecker et al. 2008; Fellows et al. 2018; Hinrichsen et al. 2021; Grouls et al. 2022; Eshleman et al. 2024). Class I HDAC inhibition is among the most densely sampled mechanisms in oncology pharmacogenomics, represented across CellGemma’s training corpora by potent sub-micromolar hydroxamates and benzamides—including Panobinostat, Belinostat, Vorinostat, Trichostatin A, and Entinostat—as well as low-affinity clinical carboxylic acid HDAC inhibitors such as valproic acid and phenylbutyrate (Phiel et al. 2001; Gurvich et al. 2004; Khan et al. 2008; Bradner et al. 2010; Lauffer et al. 2013; Kusaczuk et al. 2016; Subramanian et al. 2017; Srivatsan et al. 2020; Zhang et al. 2026). An oncology-trained foundation model therefore serves as an informative mechanistic probe: if its chemical encoder generalizes across shared target biology rather than narrow drug-lookup memorization, both matched-mechanism SCFAs and in-distribution carboxylic HDAC inhibitors should elicit at least partial Class I HDAC-inhibitory transcriptional directionality in human intestinal epithelium. Conversely, if predictions fail on both unseen SCFAs and in-distribution carboxylic HDAC inhibitors while an in-distribution hydroxamate recovers the experimental SCFA transcriptional response itself, failure points to chemical-conditioning and potency-regime constraints rather than biological incompatibility. Clarifying this boundary is also essential before deploying *in silico* screens in inflammatory bowel disease (IBD), where TNF-α downregulates epithelial butyrate transport (*SLC16A1*) and blunts butyrate responsiveness (Vancamelbeke et al. 2019; Ferrer-Picón et al. 2020; Parada-Venegas et al. 2025), pediatric stricturing Crohn’s disease progresses alongside extracellular matrix activation (Kugathasan et al. 2017), and ulcer-resident fibroblasts retain HDAC-sensitive pathological chromatin states (Koplev et al. 2026).

Executing this cross-regime diagnostic test requires controlling three methodological and screening confounders that obscure failure in conventional perturbation evaluations. First, reusing identical control replicates to construct both model input prompts and ground-truth DE vectors induces spurious correlation (Nicol et al. 2026) and can reverse model rankings when reference cells are reallocated (Zhou et al. 2026). Second, standard chemical splits frequently retain counterion salts, stereoisomers, or close structural neighbors that mask out-of-distribution collapse (Lin et al. 2026), while baseline gene expression mean and variance alone predict DE susceptibility more accurately than model attention edges, inflating unsigned DE enrichment metrics (Kendiukhov 2026). Third, industrial oncology high-throughput screening (HTS) corpora profile compounds almost exclusively at ≤5–10 µM (Subramanian et al. 2017; Srivatsan et al. 2020; Zhang et al. 2026), two to three orders of magnitude below the 0.4–10 mM concentrations required for low-affinity aliphatic and aromatic carboxylic acids to inhibit Class I HDACs in intact cells (Phiel et al. 2001; Waldecker et al. 2008; Kusaczuk et al. 2016).

In this study, we establish a leakage-aware, cell-autonomous *in silico* perturbation diagnostic benchmark evaluating `google/cellgemma-e4b` across six open human intestinal epithelial, organoid, and microphysiological RNA-seq cohorts exposed to defined gut microbial metabolites. Our initial benchmark protocol pre-specified three chemical leakage tiers, disjoint Split-Control partitioning across 2,060 inferences, and stage-gate stopping criteria in version-controlled planning documents, followed by 500 post-hoc diagnostic inferences (Sub-Experiments 4a–4d) designed after observing zero-shot failure, alongside non-inferred donor-paired temporal grounding across 95 primary human colon organoid microarrays from GSE123553 (Ferrer-Picón et al. 2020). Using this framework, we test three generalizable diagnostic questions: (i) whether a ≤10 µM HTS potency-regime hypothesis accounts for the joint failure of unseen SCFAs and in-distribution carboxylic HDAC inhibitors across 13 diagnostic arms; (ii) whether functional output recovery under an experimenter-selected Vorinostat oracle probe and concentration-matched 5 µM prompt swaps reveals chemical input decoupling and subword SMILES fragility; and (iii) how multi-seed repeat concordance (Kendall’s W), cohort-divergent baseline prior collapse versus conserved ribosomal downregulation, and unsigned DE metrics miscalibrate perturbation model evaluation.

## 2. Materials and Methods

### 2.1 External Benchmark Cohorts and Primary Colon Organoid Dataset

Six open-access human RNA-seq datasets (GSE200309, GSE298547, GSE198478, GSE312490, GSE228409, and GSE135428) were retrieved from the National Center for Biotechnology Information Gene Expression Omnibus (NCBI GEO) without restricted-access data applications (Grouls et al. 2022; Kabir et al. 2025; Foley et al. 2022; Sami et al. 2026; Yu et al. 2023; Trapecar et al. 2020). Together, these six cohorts provided 21 experimental perturbation contrasts comprising 19 human intestinal epithelial or enteroid contrasts and 2 auxiliary gut–liver microphysiological system (MPS) hepatic tissue contrasts retained from GSE135428 because colonic epithelial arms lacked perturbed replicates (Trapecar et al. 2020). An additional 95 Affymetrix human microarray profiles (GPL20650) from GSE123553 were analyzed strictly as an orthogonal biological reference for primary non-malignant human colonoid butyrate dynamics and were not submitted to CellGemma GPU inference (Ferrer-Picón et al. 2020). The complete cohort inventory is summarized below.

| **GEO Accession** | **Primary Study** | **Cellular System** | **Perturbations, Concentrations, and Timepoints** | **Contrasts (*n*)** | **Split-Control Units** | **Role in Study** |
|---|---|---|---|---|---|---|
| GSE200309 | (Grouls et al. 2022) | Human iPSC-derived intestinal epithelium | Butyrate, propionate, acetate (1 mM, 10 mM; 24 h) | 6 | 18 | Tier 3 RNA-seq benchmark + 4a/4b diagnostics |
| GSE298547 | (Kabir et al. 2025) | Human Caco-2 and HCT116 colonic lines | Caco-2 butyrate (16 h); HCT116 butyrate, propionate, acetate (6 h DMEM), butyrate (24 h DMEM/HPLM), Entinostat (1 µM wet-lab; 24 h HPLM) | 7 | 21 | Tier 1 (Entinostat) & Tier 3 benchmark + 4a–4c diagnostics |
| GSE198478 | (Foley et al. 2022) | Human T84 colonic monolayers | Butyrate (5 mM), secondary bile acid mix (LCA + DCA + UDCA, 50 µM), combination (24 h) | 3 | 6 | Tier 3 & combinatorial bile-acid benchmark |
| GSE312490 | (Sami et al. 2026) | Primary human neonatal enteroids | Urolithin A (100 µM; 24 h) ± NEC dysbiotic bacterial challenge | 2 | 4 | Tier 3 primary organoid inflammation benchmark |
| GSE228409 | (Yu et al. 2023) | Human SW480 colonic cells | Indole-3-lactic acid (ILA) under lipopolysaccharide (LPS) stimulation | 1 | 3 | Tier 3 indole inflammation benchmark |
| GSE135428 | (Trapecar et al. 2020) | Human ulcerative colitis gut–liver MPS (hepatic tissue) | Multi-SCFA mixture ± effector CD4+ T-cell acute inflammation | 2 | 6 | Auxiliary combinatorial cross-tissue comparator |
| GSE123553 | (Ferrer-Picón et al. 2020) | Primary human colonic organoids (EpOCs, d-EpOCs; 4 donors) | Sodium butyrate (0.5 mM, 5 mM) across 1 h, 3 h, 6 h, and 24 h (95 microarrays) | 16 (time × dose) | Donor-paired (*n* = 3–4) | Orthogonal biological temporal grounding only (no GPU inference) |

For GSE123553, raw CEL files from undifferentiated stem-like epithelial organoid cultures (EpOCs, *n* = 47 arrays) and differentiated colonic organoid cultures (d-EpOCs, *n* = 48 arrays) across four healthy donors (donors 237, 241, 243, and 245) were GC-RMA normalized with Brainarray Entrez custom chip definition files (Dai et al. 2005) and mapped to 17,710 human protein-coding HGNC symbols (Ferrer-Picón et al. 2020). All analyses were restricted to donor-level or independent biological-replicate bulk profiles to prevent single-cell pseudoreplication. All biological interpretations were scoped strictly to cell-autonomous *in silico* postbiotic perturbation rather than live bacterial administration or clinical efficacy.

### 2.2 Training-Corpus Chemical Overlap and Leakage Tier Classification

All four small-molecule pharmacogenomic training corpora documented for `google/cellgemma-e4b` were audited directly from primary compound metadata tables (Google DeepMind 2026). Tahoe-100M contains 379 unique drug structures profiled across approximately three concentrations between 0.05 µM and 5 µM in 50 cancer cell lines, corresponding to the ∼1,100 drug–dose conditions reported in its study abstract (Zhang et al. 2026). The remaining corpora comprised EmeraldBay (27 oncology compounds) (Google DeepMind 2026), LINCS L1000 (GSE92742 and GSE70138; 21,295 `trt_cp` small-molecule perturbations screened primarily at ≤10 µM) (Subramanian et al. 2017), and SciPlex 3 (GSE139944; 188 compounds screened at 0.01, 0.1, 1, and 10 µM across 4,992 hashed wells) (Srivatsan et al. 2020). Every compound in a curated 20-metabolite gut postbiotic panel plus synthetic controls was standardized in RDKit (Landrum et al. 2024) using `LargestFragmentChooser` counterion stripping and canonical isomeric SMILES generation. Full 27-character InChIKey hashes, 14-character planar connectivity blocks, and normalized synonyms were cross-matched against all four corpora (Lin et al. 2026), alongside 2,048-bit radius-2 Morgan (ECFP4) Tanimoto nearest-neighbor similarity calculations (Rogers and Hahn 2010).

Across the 20-metabolite candidate panel, 7/20 metabolites matched at least one training record by planar connectivity or name, whereas 13/20 had zero exact or planar InChIKey matches across all four corpora (Figure 1A). Stereochemical auditing separated the panel into three leakage tiers. Tier 1 (Exact In-Distribution; 5/20 panel metabolites) matched exact canonical SMILES or parent counterion forms, comprising indole-3-propionic acid (IPA), lithocholic acid (LCA), deoxycholic acid (DCA), L-lactate, and spermidine, together with synthetic HDACi controls Vorinostat and Entinostat. Tier 2 (Stereoisomer Trap; 2/20 panel metabolites) matched only the 14-character planar InChIKey connectivity block of epimeric training molecules: isoallolithocholic acid (isoalloLCA) collided with LCA, and ursodeoxycholic acid (UDCA) collided with chenodeoxycholic acid (CDCA). Tier 3 (Strict Zero-Shot by exact/planar structure; 13/20 panel metabolites) lacked any InChIKey or synonym match across all four corpora, encompassing butyrate, propionate, acetate, valerate, ILA, urolithin A (UroA), indole-3-acetic acid, indole-3-carboxaldehyde, kynurenic acid, 3-oxolithocholic acid, succinate, putrescine, and gamma-aminobutyric acid. Across these 13 Tier 3 metabolites, maximum ECFP4 Tanimoto similarity to the nearest training-corpus neighbor ranged from 0.211 to 0.691, including 0.440 for butyrate and 0.583 for valerate against oleic acid in Tahoe-100M, 0.381 for butyrate against divalproex sodium in SciPlex 3, and 0.691 for 3-oxolithocholic acid against LCA in L1000 Touchstone (Supplementary Table S1). Within the 21 evaluated RNA-seq contrasts, *n* = 1 tested a standalone Tier 1 synthetic drug control (Entinostat in HCT116), *n* = 0 tested standalone Tier 2 agents (UDCA appeared only within the GSE198478 bile-acid mixture, and no open human gut RNA-seq cohort profiled standalone isoalloLCA or standalone Tier 1 metabolites), *n* = 16 tested standalone Tier 3 metabolites, and *n* = 4 tested combinatorial mixtures (Figure 1B). Because Tier 1 (*n* = 1) and Tier 3 (*n* = 16) also differ in compound class, micromolar versus millimolar dosing, and HCT116 L1000 core-line membership, Tier 1 serves strictly as a positive-control technical anchor rather than a covariate-matched comparator.

**Figure 1.**
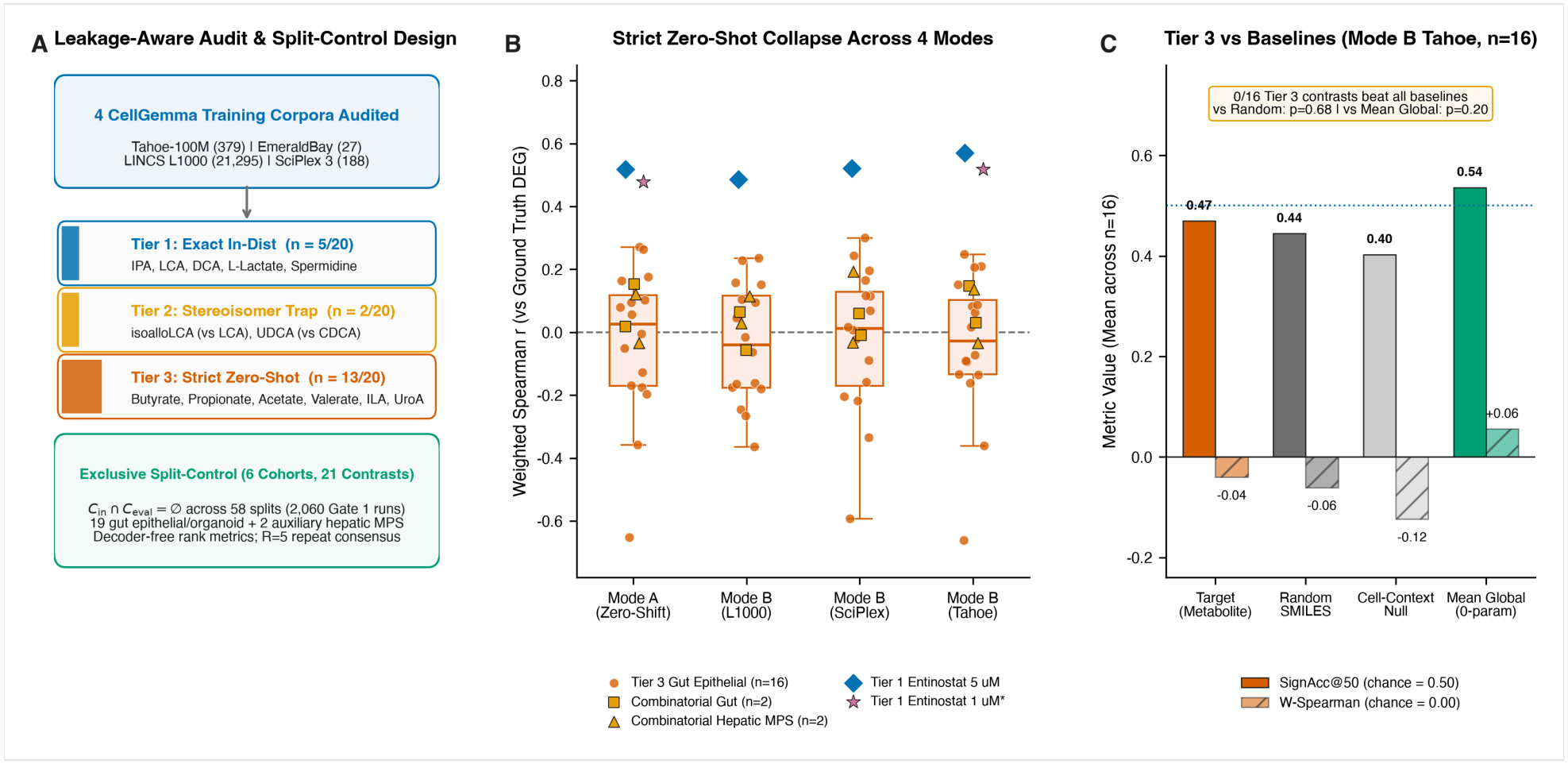
Leakage-Aware Split-Control Benchmark Design and Strict Zero-Shot Collapse. •**Panel A (Leakage-Aware Audit & Split-Control Design):** Schematic of the chemical overlap audit across all four `google/cellgemma-e4b` small-molecule training corpora (Tahoe-100M [379 unique compounds across ∼1,100 drug–dose conditions], EmeraldBay [27], LINCS L1000 [21,295], and SciPlex 3 [188]) and the disjoint Split-Control evaluation workflow. Auditing 20 candidate gut microbial metabolites identified 5/20 Tier 1 exact or salt in-distribution compounds (IPA, LCA, DCA, L-lactate, spermidine), 2/20 Tier 2 stereoisomer connectivity traps (isoalloLCA matching LCA; UDCA matching CDCA), and 13/20 Tier 3 strict zero-shot metabolites lacking exact or planar InChIKey matches (butyrate, propionate, acetate, valerate, ILA, urolithin A, and seven additional postbiotics). Across six open RNA-seq cohorts (21 contrasts: 19 human gut epithelial/enteroid and 2 auxiliary hepatic MPS), disjoint control partitions (*C*_in_ ∩ *C*_eval_ = ∅; 58 splits; 2,060 benchmark runs; *R* = 5 repeat seeds) were scored using decoder-free Stage-1 rank metrics. •**Panel B (Strict Zero-Shot Collapse Across 4 Modes):** Distribution of significance-weighted Spearman rank correlation (W-Spearman versus ground-truth DEGs) across Mode A (Zero-Shift), Mode B (L1000), Mode B (SciPlex), and Mode B (Tahoe). Orange circles and boxplots denote Tier 3 gut epithelial strict zero-shot contrasts (*n* = 16; means −0.024 to −0.040), yellow squares denote combinatorial gut mixtures (*n* = 2, GSE198478), yellow triangles denote auxiliary combinatorial hepatic MPS contrasts (*n* = 2, GSE135428), blue diamonds denote the Tier 1 Entinostat positive-control anchor at 5 µM (*n* = 1; +0.486 to +0.570), and pink stars denote wet-lab concentration-matched Tier 1 Entinostat at 1 µM (+0.478 in Mode A; +0.518 in Mode B Tahoe). The horizontal dashed line indicates zero correlation (0.0). •**Panel C (Tier 3 vs Baselines, Mode B Tahoe, *n* = 16):** Mean SignAcc@50 (solid bars; dotted horizontal reference at 0.50) and mean W-Spearman (hatched bars; solid zero line) across the *n* = 16 Tier 3 contrasts in Mode B Tahoe comparing Target (Metabolite) prompts (SignAcc@50 = 0.470; W-Spearman = −0.040) against structure-shuffled Random SMILES (0.445; −0.061; two-sided paired permutation *p* = 0.6781 for W-Spearman), Cell-Context Null (0.403; −0.124), and zero-parameter Mean Global (0.536; +0.056; *p* = 0.1998 for W-Spearman). Across all 16 Tier 3 contrasts, 0/16 simultaneously beat Random SMILES, Mean Global, and the Vorinostat oracle probe.

### 2.3 Exclusive Split-Control Preprocessing and Official CellGemma Inference

To prevent mathematical spurious correlation caused by sharing control replicates between model inputs and ground-truth DE calculations (Nicol et al. 2026; Zhou et al. 2026), control biological replicates in every RNA-seq contrast were partitioned deterministically into disjoint Input Controls (*C*_in_) and Evaluation Controls (*C*_eval_) satisfying *C*_in_ ∩ *C*_eval_ = ∅. Cohorts with *n* = 3 control replicates (16/21 contrasts across GSE200309, GSE298547, GSE228409, and GSE135428) used three circular 1-versus-2 partitions (|*C*_in_| = 1, |*C*_eval_| = 2). Cohort GSE198478 (*n* = 6 controls) used two balanced 3-versus-3 partitions, and GSE312490 (*n* = 7 controls across two batches) used two batch-stratified partitions, yielding 58 exclusive Split-Control evaluation units. Ground-truth DE statistics were computed strictly between treated replicates and *C*_eval_ using PyDESeq2 (`∼ condition`, or `∼ batch + condition` in GSE312490) for count matrices (Muzellec et al. 2023) and empirical-Bayes moderated *t*-statistics (`limma-trend` on log_2_(x + 1)) for continuous matrices in GSE228409 and GSE135428 (Ritchie et al. 2015). For GSE123553 microarrays, donor-paired moderated *t*-tests were computed on within-donor differences (Δ_g,d_ = *X*_g,d,trt_ - *X*_g,d,ctrl_, *n* = 3–4 donors) (Ritchie et al. 2015) with Benjamini–Hochberg false discovery rate (FDR) adjustment (Benjamini and Hochberg 1995).

Input profiles in *C*_in_ were filtered to validated human protein-coding uppercase HGNC symbols, library-size normalized, log(1 + x) transformed, and sorted in descending order to retain the top 1,000 expressed non-zero genes for the `Source:` prompt field (Google DeepMind 2026). Four calibration modes were evaluated for the `Mean Global prediction:` field. Mode A (Zero-Shift) set `Mean Global prediction:` identical to `Source:` to test unshifted transfer onto bulk and organoid assays. Mode B (Tahoe, L1000, and SciPlex) added the official corpus-specific `mean_delta_global.json` shift vector (max(0, ctrl_e_xpr +mean_v_ec)) released with `google/cellgemma-e4b` before top-1,000 ranking (Google DeepMind 2026). Prompts adhered without modification to the official `google/cellgemma-e4b` template (`Gemma4ForCausalLM`, revision `6212145e0131d3744171739ea5232afc6aaa7c76`, 4.5B effective / 8B total parameters, bfloat16 precision) using double-newline delimiters, `add_special_tokens=False`, explicit `<turn|>` stopping, and no system prompt or thinking tokens (Google DeepMind 2026; Gemma Team et al. 2024). Every condition was sampled across *R* = 5 independent seeds (`do_sample=True`, temperature = 0.7, max_new_tokens = 512) on NVIDIA A100-SXM4-40GB GPUs via an idempotent runner flushing every 100 prompts; greedy decoding and 2,048-token budgets were not evaluated.

### 2.4 Decoder-Free Evaluation Metrics, Tie-Averaged AUPRC, and Baseline Controls

Because pretrained Stage-2 `ExpressionDecoder` networks are assay-specific and unfiltered Stage-2 vectors exhibit `mean_delta_global.json` inflation (Google DeepMind 2026; Mane 2026), primary evaluation used decoder-free Stage-1 residual gene tokens (`+GENE` and `-GENE`). Across *R* = 5 repeat seeds per split, signed gene rank scores were aggregated into consensus upregulated and downregulated lists. Multi-seed stability was quantified via pairwise active-set Jaccard similarity and Kendall’s coefficient of concordance (Kendall’s W). Directional accuracy was quantified via top-50 interleaved directional sign accuracy (SignAcc@50) and significance-weighted Spearman rank correlation (W-Spearman, weighted by |*s*_g_| of the ground-truth DESeq2 Wald or moderated-*t* statistic), supplemented by 12-module gut pathway normalized enrichment score correlation (Pathway NES *r*). Specifically, SignAcc@50 filtered consensus upregulated and downregulated predictions to genes present in the ground-truth DE table, interleaved them strictly by rank (up rank 1, down rank 1, up rank 2, down rank 2) with deduplication, truncated the list to at most 50 genes, and restricted evaluation to genes with non-zero ground-truth statistics; the per-contrast denominator was recorded as `n_eval_top50`.

After initial benchmark execution, we identified and corrected two structural metric artifacts affecting sparse 512-token outputs, which emit ∼160–240 active genes and assign zero to ∼14,900 unemitted genes. Full-genome zero-padded DE AUROC is compressed near 0.51 when contrasts contain thousands of DEGs, and naive stable sorting leaks ground-truth *p*-value row ordering across zero-score ties. We therefore implemented an analytical tie-averaged area under the precision–recall curve (Tie-Avg AUPRC) computing the closed-form expected average precision across all uniform permutations within equal-score tie groups, guaranteeing exact invariance to input row order. We paired Tie-Avg AUPRC with top-50 precision (Prec@50), one-sided Fisher’s exact enrichment odds ratio (Fisher OR@50, applying Haldane–Anscombe +0.5 continuity correction only when a contingency cell equaled zero), and expressed-vocabulary Vocab AUROC restricted to the union of candidate and emitted genes (using a top-10% |*s*_g_| fallback when fewer than 10 genes met FDR < 0.05 and |log_2_FC| ≥ 0.5, as in GSE228409). Because Prec@50, Fisher OR@50, and Vocab AUROC are unsigned magnitude metrics, baseline expression bias or sign-inverted predictions can yield elevated enrichment despite opposite directionality. For example, HCT116 6 h acetate yielded Fisher OR@50 = 2.76 despite W-Spearman = −0.661, and GSE200309 10 mM acetate yielded Vocab AUROC = 0.692–0.711 on 60 high-expression DEGs versus 0.534–0.538 for Entinostat on 5,895 DEGs, necessitating joint interpretation with signed metrics.

Because DEG up/down asymmetry shifts theoretical 0.500 sign expectations across contrasts, Tier 3 predictions were benchmarked directly against five empirical and zero-parameter control baselines (Ahlmann-Eltze et al. 2025; Viñas Torné et al. 2025; Kendiukhov 2026): (i) structure-shuffled Random SMILES (`CC(C)CC(C)C(=O)N(C)C`, *N,N*,2,4-tetramethylpentanamide, 50 µM); (ii) Cell-Context Null (permuted `Source:` gene ranks); (iii) zero-parameter static Mean Global (`mean_delta_global.json` shift without LLM residuals, defined in all three Mode B calibrations); (iv) an experimenter-selected reference-mechanism oracle prompt for Vorinostat (5 µM, `O=C(CCCCCCC(=O)Nc1ccccc1)NO`); and (v) zero-parameter baseline expression-mean and input-variance rankers. In the 16/21 contrasts with *n* = 3 controls where 1-versus-2 partitioning yielded |*C*_in_| = 1, cross-replicate input variance was undefined and deterministically fell back to baseline expression mean, leaving distinct input-variance rankings in the 5/21 contrasts with | *C*_in_| ≥ 2 (GSE198478 and GSE312490). Two-sided paired sign-flip permutation *p*-values across the *n* = 16 Tier 3 contrasts are reported descriptively without multiplicity adjustment, noting that several contrasts originate from shared cohorts and control pools.

### 2.5 Post-Hoc Lexical-versus-Structural Swaps, Potency-Regime Ladder, and Inference Accounting

Following the pre-specified 2,060-inference benchmark (hereafter Gate 1), 500 post-hoc diagnostic inferences (100 newly executed split–mode–arm conditions × *R* = 5 seeds; 3.93 Colab A100 compute units total: 3.19 CU for Sub-Experiments 4a–4c and 0.74 CU for Sub-Experiment 4d; 0 parse failures) were conducted within a strict ≤500-prompt compute cap across four sub-experiments. In Sub-Experiment 4a and Sub-Experiment 4b, the reference arms VV (Vorinostat 5 µM), BB (target butyric acid at 5,000 µM in Caco-2 and 10,000 µM in GSE200309), and Random Decoy were reused directly from the frozen 2,060-inference benchmark rather than re-executed. Complete inference accounting summing to 2,560 total GPU runs is detailed below.

| **Execution Stage** | **Calibration Modes** | **Experimental and Control Arms** | **Split–Mode Conditions** | **GPU Inferences (*R* = 5)** | **Parse Failures** |
|---|---|---|---|---|---|
| Initial Benchmark | Mode A, Mode B Tahoe | Target metabolite (58 splits × 2 modes = 116) + Random SMILES, Cell-Context Null, Vorinostat oracle (30 splits × 3 arms × 2 modes = 180) | 296 | 1,480 | 0 |
| Initial Benchmark | Mode B L1000, Mode B SciPlex | Target metabolite (58 splits × 2 modes = 116) | 116 | 580 | 0 |
| Diagnostic Sub-Exp. 4a | Mode A (split 0), Mode B Tahoe (splits 0–1) | 7 new swap/tokenization arms (VB 5 µM, BV 5 µM, Unknown+Vor 5 µM, Vor+Decoy 5 µM, Vor 5,000 µM, sodium butyrate 5,000 µM, non-canonical O=C(O)CCC 5,000 µM) across 2 cohorts (6 cells); VV, BB, and Random Decoy reused | 42 | 210 | 0 |
| Diagnostic Sub-Exp. 4b | Mode A (split 0), Mode B Tahoe (splits 0–1) | 7 new HDACi/SCFA ladder arms (Panobinostat 1 µM, Belinostat 1 µM, Trichostatin A 1 µM, Tacedinaline 5 µM, Valproic acid 1,000 µM, Sodium Phenylbutyrate 1,000 µM, Valeric acid 5,000 µM) across 2 cohorts (6 cells) | 42 | 210 | 0 |
| Diagnostic Sub-Exp. 4c | Mode A, Mode B Tahoe (all 3 splits) | Wet-lab concentration-matched Entinostat 1 µM in GSE298547 HCT116 24 h (3 splits × 2 modes) | 6 | 30 | 0 |
| Diagnostic Sub-Exp. 4d | Mode B Tahoe (split 0) | 2 non-HDACi 4/4-corpus anticancer negative controls (Trametinib 1 µM, 5-Fluorouracil 5 µM) across 5 control_group_key-deduplicated slots covering 9/10 butyrate/propionate and 3/6 non-HDACi Tier 3 contrasts | 10 | 50 | 0 |
| **Total** | **4 Calibration Modes** | **All Benchmark and Diagnostic Arms** | **512** | **2,560** | **0** |

In Sub-Experiment 4a, `Drug name:` and `Drug SMILES:` were crossed across six matched epithelial Split-Control cells derived from *n* = 2 independent biological contrasts (GSE200309 10 mM butyrate 24 h and GSE298547 Caco-2 butyrate 16 h; Mode B Tahoe splits 0–1 plus Mode A split 0). Because cell BB reused 5,000/10,000 µM benchmark prompts rather than a 5 µM butyric acid prompt, 2×2 main effects mix prompt identity with a 1,000- to 2,000-fold concentration change. We therefore used strictly concentration-matched 5 µM pairwise differences (VV − VB, VV − BV, and Unknown+Vor minus Vor+Decoy) as our primary unconfounded comparisons, alongside descriptive 2×2 decompositions reporting both main-effect-only SMILES share, |SMILES| / (|Name| + |SMILES|), and interaction-inclusive SMILES share, |SMILES| / (|Name| + |SMILES| + |Interaction|). Because the six cells came from *n* = 2 contrasts, no pseudoreplicated *p*-values were computed. Non-canonical SMILES sensitivity (`O=C(O)CCC` versus canonical `CCCC(=O)O` at 5,000 µM) was tested solely on unseen butyrate.

In Sub-Experiment 4b, 11 diagnostic arms spanning 10 unique chemical structures (Butyric acid and Sodium butyrate share the parent butyrate structure) were evaluated against epithelial butyrate ground-truth DEGs across the same six GSE200309 and Caco-2 cells, while two Entinostat arms (5 µM initial benchmark and 1 µM Sub-Experiment 4c) were evaluated separately against Entinostat’s own ground-truth DEGs in HCT116 24 h (13 arms across 11 unique molecules total). Literature potency values were separated into cell-free biochemical HDAC1 or nuclear-extract IC_50_ ranges and whole-cell HDAC-inhibition effective ranges using primary enzymatic and cellular studies (Phiel et al. 2001; Davie 2003; Gurvich et al. 2004; Sekhavat et al. 2007; Khan et al. 2008; Waldecker et al. 2008; Bradner et al. 2010; Lauffer et al. 2013; Kusaczuk et al. 2016; Yuille et al. 2018; Luu et al. 2021). For Sodium Phenylbutyrate, prompts paired `Drug name:` Sodium Phenylbutyrate (matching SciPlex 3, which stores covalent `[Na]OC(=O)CCCC1=CC=CC=C1`) with canonical free-acid SMILES `O=C(O)CCCc1ccccc1` matching LINCS L1000. Finally, we defined the Prior Collapse Index (PCI) as the fraction of consensus downregulated (`-GENE`) calls falling within the input `Source:` top-200 baseline genes, and tracked the fraction of consensus downregulated calls encoding cytoplasmic ribosomal proteins (`RPL*` and `RPS*`). In Sub-Experiment 4d (50 A100 inferences; 0.74 CU; 0 parse failures), we quantified the generic in-distribution oncology-drug prior using two potent non-HDACi anticancer agents verified by exact canonical SMILES and exact InChIKey across all four training corpora (Tahoe-100M, EmeraldBay, LINCS L1000, and SciPlex 3): Trametinib (1 µM, MEK1/2 inhibitor, `LIRYPHYGHXZJBZ-UHFFFAOYSA-N`) and 5-Fluorouracil (5 µM, colorectal antimetabolite concentration-matched to Vorinostat, `GHASVSINZRGABV-UHFFFAOYSA-N`). Exploiting `control_group_key` deduplication on `split_0` (Mode B Tahoe) across five slots (`GSE200309__control_water`, `GSE298547__HCT116_6h_vehicle`, `GSE298547__Caco2_DMEM_16hr_Vehicle`, `GSE198478__Control`, and `GSE298547__HCT116_HPLM_24h_DMSO`) covered 9/10 butyrate/propionate contrasts across all three epithelial cohorts, all 3/3 acetate non-HDACi Tier 3 contrasts, 2 T84 bile-acid combinatorial contrasts, and Tier 1 Entinostat (15 contrasts total) while staying within the 500-prompt diagnostic budget (`GSE298547__HCT116_24h_butyrate` omitted solely by budget cap), enabling exact side-by-side comparison against Vorinostat (5 µM), Target, and Random Decoy on the identical `split_0` partition.

## 3. Results

### 3.1 Three-Tier Leakage Audit Reveals Complete Strict Zero-Shot Collapse

Figure 1 and Table 1 summarize the chemical overlap audit across all four CellGemma small-molecule training corpora and the resulting predictive performance across 2,060 initial benchmark inferences and 30 matched 1 µM Entinostat runs. Across all four calibration modes, predictive performance differed markedly between the Tier 1 in-distribution synthetic HDACi positive-control anchor and Tier 3 strict zero-shot gut microbial metabolites (Figure 1B, Table 1A). In HCT116 cells at 24 h (*n* = 1), Tier 1 Entinostat achieved high directional concordance with its cognate ground truth at 5 µM across all four modes (SignAcc@50 = 0.760–0.820; W-Spearman = +0.486 to +0.570) and maintained comparable accuracy at its exact 1 µM wet-lab concentration in the two evaluated modes (SignAcc@50 = 0.767 in Mode A and 0.787 in Mode B Tahoe; W-Spearman = +0.478 and +0.518). Conversely, Tier 3 strict zero-shot microbial metabolites (*n* = 16 contrasts spanning butyrate, propionate, acetate, ILA, and urolithin A) yielded near-zero rank correlation across every calibration mode, with mean SignAcc@50 = 0.468–0.472 and mean W-Spearman = −0.024 to −0.040 (Table 1A). Combinatorial multi-compound exposures (*n* = 4: two T84 colonic mixtures in GSE198478 and two auxiliary hepatic MPS SCFA arms in GSE135428) remained modest (SignAcc@50 = 0.536–0.563; W-Spearman = +0.038 to +0.070). Notably, the L1000-overlapping secondary bile acid mixture containing Tier 2 UDCA in T84 monolayers yielded W-Spearman = +0.148 in Mode B Tahoe and +0.153 in Mode A, failing to exceed its paired Random SMILES decoy (+0.154 and +0.236, respectively).

**Table 1.**
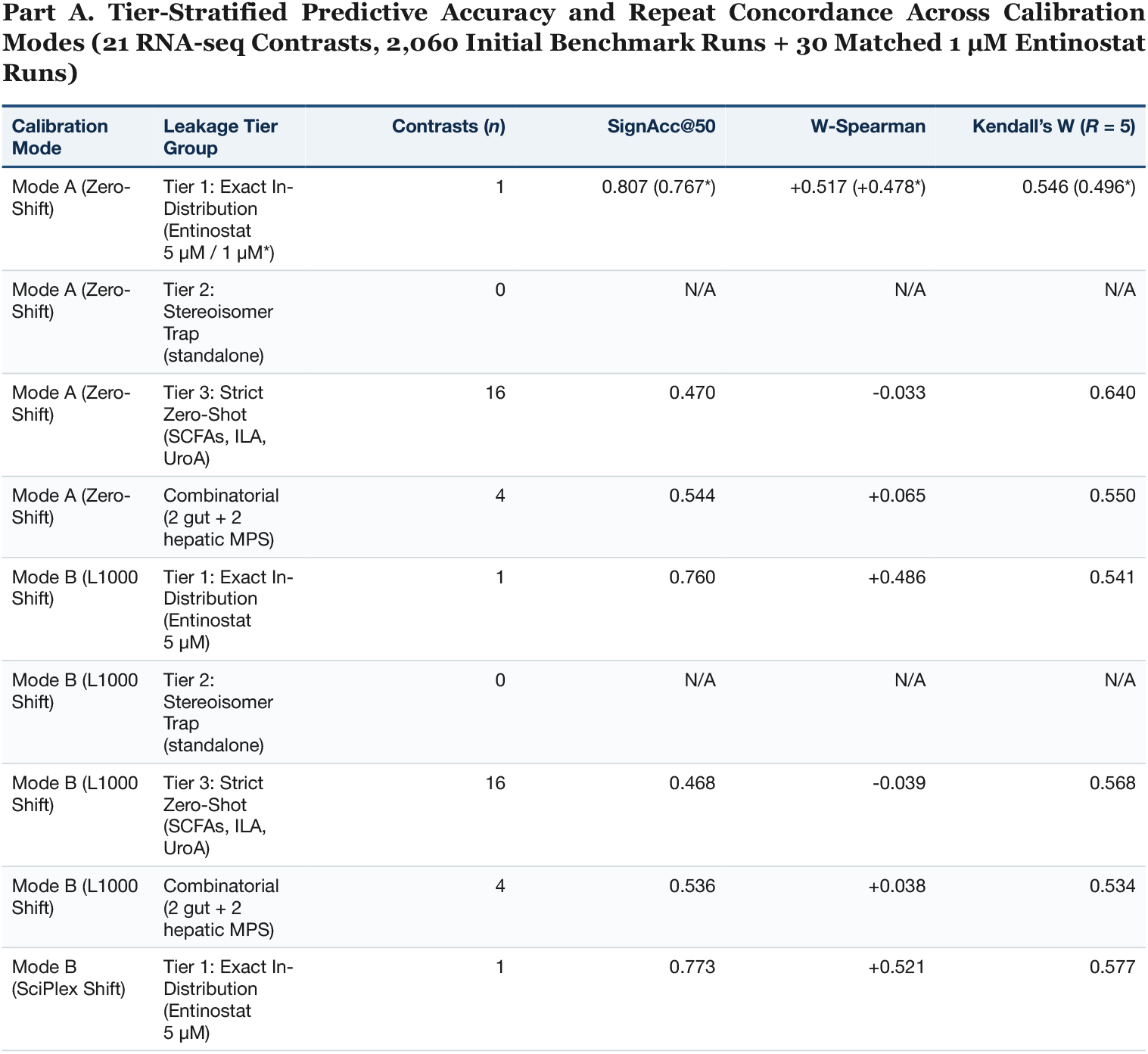
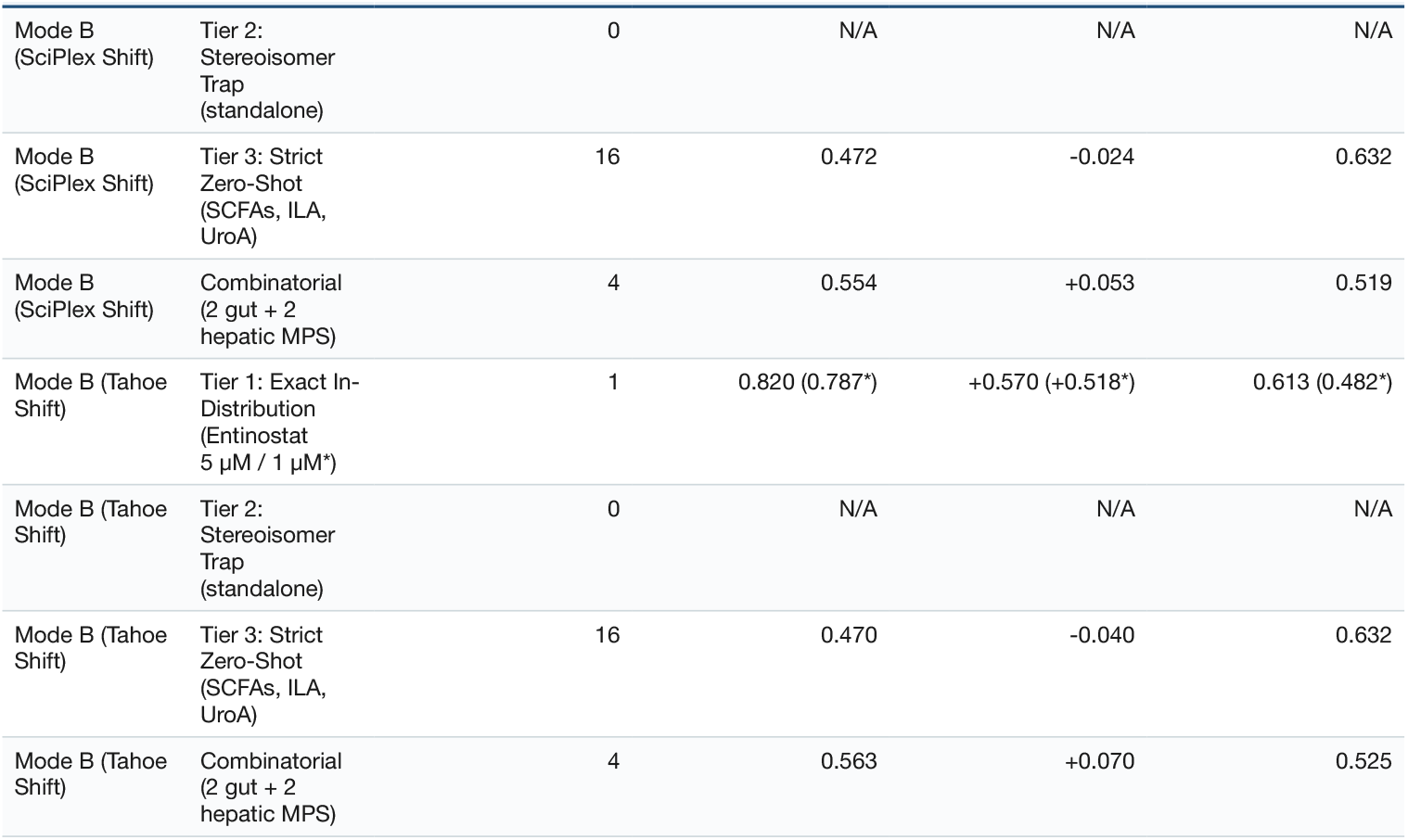
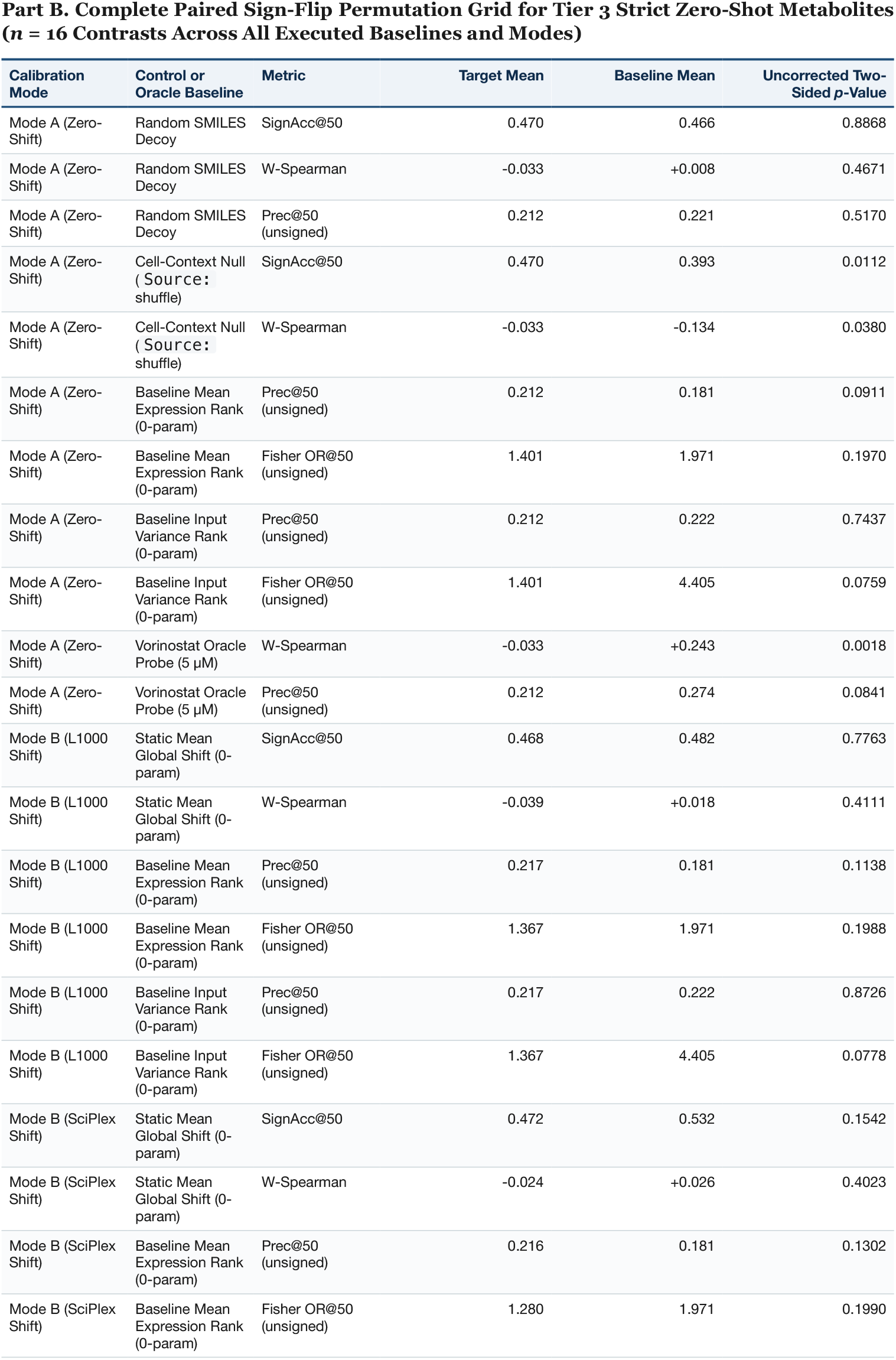
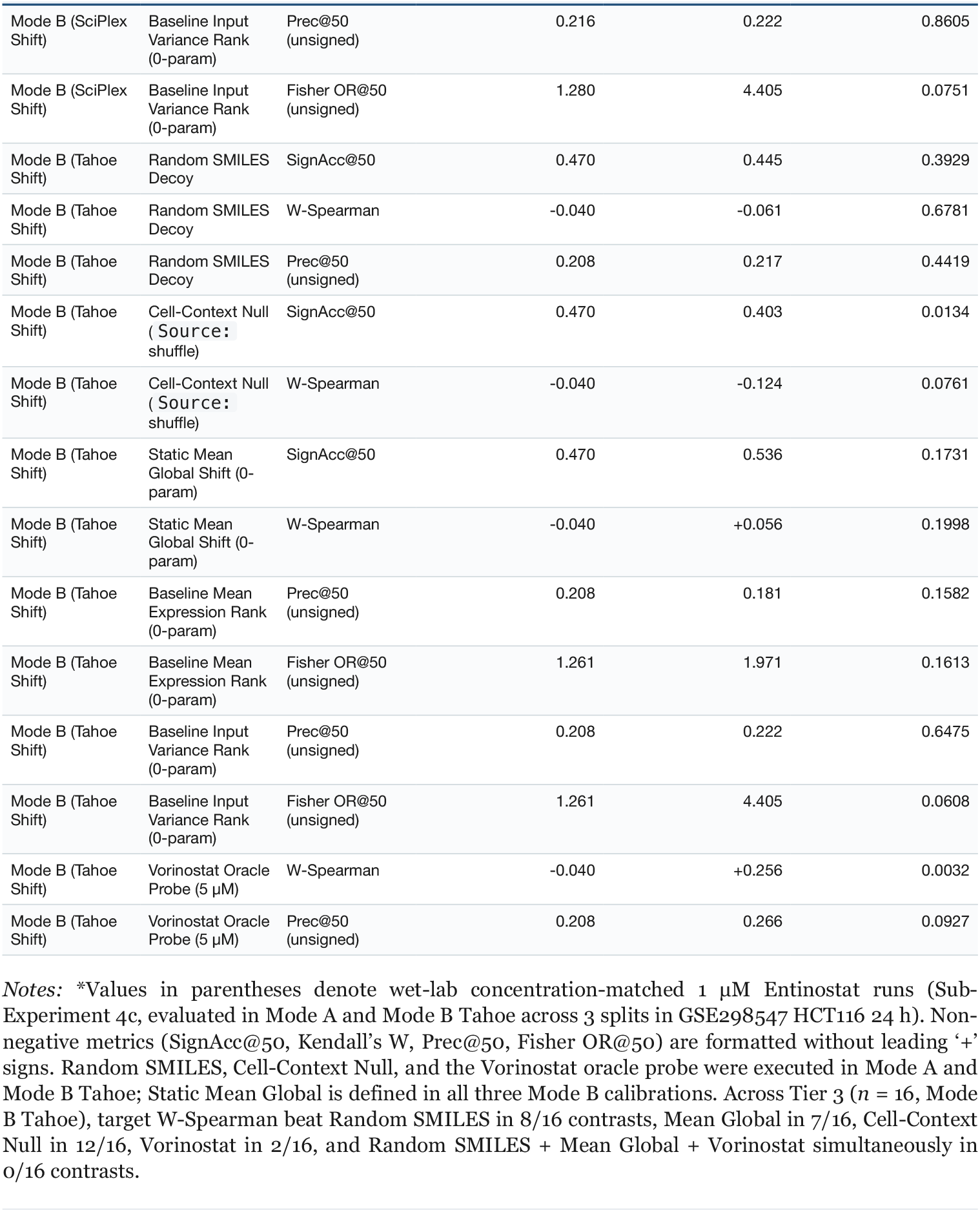
Three-Tier Leakage-Stratified Benchmark Performance and Complete Tier 3 Baseline Permutation Grid.

| **Calibration Mode** | **Leakage Tier Group** | **Contrasts (*n*)** | **SignAcc@50** | **W-Spearman** | **Kendall’s W (*R* = 5)** |
|---|---|---|---|---|---|
| Mode A (Zero-Shift) | Tier 1: Exact In-Distribution (Entinostat 5 µM / 1 µM*) | 1 | 0.807 (0.767*) | +0.517 (+0.478*) | 0.546 (0.496*) |
| Mode A (Zero-Shift) | Tier 2: Stereoisomer Trap (standalone) | 0 | N/A | N/A | N/A |
| Mode A (Zero-Shift) | Tier 3: Strict Zero-Shot (SCFAs, ILA, UroA) | 16 | 0.470 | -0.033 | 0.640 |
| Mode A (Zero-Shift) | Combinatorial (2 gut + 2 hepatic MPS) | 4 | 0.544 | +0.065 | 0.550 |
| Mode B (L1000 Shift) | Tier 1: Exact In-Distribution (Entinostat 5 µM) | 1 | 0.760 | +0.486 | 0.541 |
| Mode B (L1000 Shift) | Tier 2: Stereoisomer Trap (standalone) | 0 | N/A | N/A | N/A |
| Mode B (L1000 Shift) | Tier 3: Strict Zero-Shot (SCFAs, ILA, UroA) | 16 | 0.468 | -0.039 | 0.568 |
| Mode B (L1000 Shift) | Combinatorial (2 gut + 2 hepatic MPS) | 4 | 0.536 | +0.038 | 0.534 |
| Mode B (SciPlex Shift) | Tier 1: Exact In-Distribution (Entinostat 5 µM) | 1 | 0.773 | +0.521 | 0.577 |
| Mode B (SciPlex Shift) | Tier 2: Stereoisomer Trap (standalone) | 0 | N/A | N/A | N/A |
| Mode B (SciPlex Shift) | Tier 3: Strict Zero-Shot (SCFAs, ILA, UroA) | 16 | 0.472 | -0.024 | 0.632 |
| Mode B (SciPlex Shift) | Combinatorial (2 gut + 2 hepatic MPS) | 4 | 0.554 | +0.053 | 0.519 |
| Mode B (Tahoe Shift) | Tier 1: Exact In-Distribution (Entinostat 5 µM / 1 µM*) | 1 | 0.820 (0.787*) | +0.570 (+0.518*) | 0.613 (0.482*) |
| Mode B (Tahoe Shift) | Tier 2: Stereoisomer Trap (standalone) | 0 | N/A | N/A | N/A |
| Mode B (Tahoe Shift) | Tier 3: Strict Zero-Shot (SCFAs, ILA, UroA) | 16 | 0.470 | -0.040 | 0.632 |
| Mode B (Tahoe Shift) | Combinatorial (2 gut + 2 hepatic MPS) | 4 | 0.563 | +0.070 | 0.525 |
| **Calibration Mode** | **Control or Oracle Baseline** | **Metric** | **Target Mean** | **Baseline Mean** | **Uncorrected Two-Sided *p*-Value** |
| Mode A (Zero-Shift) | Random SMILES Decoy | SignAcc@50 | 0.470 | 0.466 | 0.8868 |
| Mode A (Zero-Shift) | Random SMILES Decoy | W-Spearman | -0.033 | +0.008 | 0.4671 |
| Mode A (Zero-Shift) | Random SMILES Decoy | Prec@50 (unsigned) | 0.212 | 0.221 | 0.5170 |
| Mode A (Zero-Shift) | Cell-Context Null (Source: shuffle) | SignAcc@50 | 0.470 | 0.393 | 0.0112 |
| Mode A (Zero-Shift) | Cell-Context Null (Source: shuffle) | W-Spearman | -0.033 | -0.134 | 0.0380 |
| Mode A (Zero-Shift) | Baseline Mean Expression Rank (0-param) | Prec@50 (unsigned) | 0.212 | 0.181 | 0.0911 |
| Mode A (Zero-Shift) | Baseline Mean Expression Rank (0-param) | Fisher OR@50 (unsigned) | 1.401 | 1.971 | 0.1970 |
| Mode A (Zero-Shift) | Baseline Input Variance Rank (0-param) | Prec@50 (unsigned) | 0.212 | 0.222 | 0.7437 |
| Mode A (Zero-Shift) | Baseline Input Variance Rank (0-param) | Fisher OR@50 (unsigned) | 1.401 | 4.405 | 0.0759 |
| Mode A (Zero-Shift) | Vorinostat Oracle Probe (5 µM) | W-Spearman | -0.033 | +0.243 | 0.0018 |
| Mode A (Zero-Shift) | Vorinostat Oracle Probe (5 µM) | Prec@50 (unsigned) | 0.212 | 0.274 | 0.0841 |
| Mode B (L1000 Shift) | Static Mean Global Shift (0-param) | SignAcc@50 | 0.468 | 0.482 | 0.7763 |
| Mode B (L1000 Shift) | Static Mean Global Shift (0-param) | W-Spearman | -0.039 | +0.018 | 0.4111 |
| Mode B (L1000 Shift) | Baseline Mean Expression Rank (0-param) | Prec@50 (unsigned) | 0.217 | 0.181 | 0.1138 |
| Mode B (L1000 Shift) | Baseline Mean Expression Rank (0-param) | Fisher OR@50 (unsigned) | 1.367 | 1.971 | 0.1988 |
| Mode B (L1000 Shift) | Baseline Input Variance Rank (0-param) | Prec@50 (unsigned) | 0.217 | 0.222 | 0.8726 |
| Mode B (L1000 Shift) | Baseline Input Variance Rank (0-param) | Fisher OR@50 (unsigned) | 1.367 | 4.405 | 0.0778 |
| Mode B (SciPlex Shift) | Static Mean Global Shift (0-param) | SignAcc@50 | 0.472 | 0.532 | 0.1542 |
| Mode B (SciPlex Shift) | Static Mean Global Shift (0-param) | W-Spearman | -0.024 | +0.026 | 0.4023 |
| Mode B (SciPlex Shift) | Baseline Mean Expression Rank (0-param) | Prec@50 (unsigned) | 0.216 | 0.181 | 0.1302 |
| Mode B (SciPlex Shift) | Baseline Mean Expression Rank (0-param) | Fisher OR@50 (unsigned) | 1.280 | 1.971 | 0.1990 |
| Mode B (SciPlex Shift) | Baseline Input Variance Rank (0-param) | Prec@50 (unsigned) | 0.216 | 0.222 | 0.8605 |
| Mode B (SciPlex Shift) | Baseline Input Variance Rank (0-param) | Fisher OR@50 (unsigned) | 1.280 | 4.405 | 0.0751 |
| Mode B (Tahoe Shift) | Random SMILES Decoy | SignAcc@50 | 0.470 | 0.445 | 0.3929 |
| Mode B (Tahoe Shift) | Random SMILES Decoy | W-Spearman | -0.040 | -0.061 | 0.6781 |
| Mode B (Tahoe Shift) | Random SMILES Decoy | Prec@50 (unsigned) | 0.208 | 0.217 | 0.4419 |
| Mode B (Tahoe Shift) | Cell-Context Null (Source: shuffle) | SignAcc@50 | 0.470 | 0.403 | 0.0134 |
| Mode B (Tahoe Shift) | Cell-Context Null (Source: shuffle) | W-Spearman | -0.040 | -0.124 | 0.0761 |
| Mode B (Tahoe Shift) | Static Mean Global Shift (0-param) | SignAcc@50 | 0.470 | 0.536 | 0.1731 |
| Mode B (Tahoe Shift) | Static Mean Global Shift (0-param) | W-Spearman | -0.040 | +0.056 | 0.1998 |
| Mode B (Tahoe Shift) | Baseline Mean Expression Rank (0-param) | Prec@50 (unsigned) | 0.208 | 0.181 | 0.1582 |
| Mode B (Tahoe Shift) | Baseline Mean Expression Rank (0-param) | Fisher OR@50 (unsigned) | 1.261 | 1.971 | 0.1613 |
| Mode B (Tahoe Shift) | Baseline Input Variance Rank (0-param) | Prec@50 (unsigned) | 0.208 | 0.222 | 0.6475 |
| Mode B (Tahoe Shift) | Baseline Input Variance Rank (0-param) | Fisher OR@50 (unsigned) | 1.261 | 4.405 | 0.0608 |
| Mode B (Tahoe Shift) | Vorinostat Oracle Probe (5 µM) | W-Spearman | -0.040 | +0.256 | 0.0032 |
| Mode B (Tahoe Shift) | Vorinostat Oracle Probe (5 µM) | Prec@50 (unsigned) | 0.208 | 0.266 | 0.0927 |

*Notes:* \*Values in parentheses denote wet-lab concentration-matched 1 µM Entinostat runs (Sub-Experiment 4c, evaluated in Mode A and Mode B Tahoe across 3 splits in GSE298547 HCT116 24 h). Non-negative metrics (SignAcc@50, Kendall’s W, Prec@50, Fisher OR@50) are formatted without leading ‘+’ signs. Random SMILES, Cell-Context Null, and the Vorinostat oracle probe were executed in Mode A and Mode B Tahoe; Static Mean Global is defined in all three Mode B calibrations. Across Tier 3 (*n* = 16, Mode B Tahoe), target W-Spearman beat Random SMILES in 8/16 contrasts, Mean Global in 7/16, Cell-Context Null in 12/16, Vorinostat in 2/16, and Random SMILES + Mean Global + Vorinostat simultaneously in 0/16 contrasts.

Paired sign-flip permutation comparisons against empirical and zero-parameter baselines confirmed the absence of compound-specific zero-shot signal across Tier 3 (Figure 1C, Table 1B). In Mode B Tahoe (*n* = 16), Tier 3 metabolite prompts (SignAcc@50 = 0.470; W-Spearman = −0.040) showed no statistically significant improvement over structure-shuffled Random SMILES (SignAcc@50 = 0.445, *p* = 0.3929; W-Spearman = −0.061, *p* = 0.6781) and remained numerically below the zero-parameter static Mean Global shift vector (SignAcc@50 = 0.536, *p* = 0.1731; W-Spearman = +0.056, *p* = 0.1998). Similar non-superiority relative to Random SMILES, Mean Global, and zero-parameter baseline expression/variance rankers held across Mode A, Mode B L1000, and Mode B SciPlex, although with *n* = 16 correlated contrasts these non-significant *p*-values indicate lack of predictive gain rather than formal statistical equivalence (Table 1B). Target prompts modestly exceeded Cell-Context Null (`Source:` rank permutation) on SignAcc@50 in Mode A (0.470 versus 0.393, uncorrected *p* = 0.0112; W-Spearman −0.033 versus −0.134, *p* = 0.0380) and Mode B Tahoe (0.470 versus 0.403, *p* = 0.0134), whereas the Mode B Tahoe W-Spearman difference (−0.040 versus −0.124, *p* = 0.0761) did not reach nominal significance. In pairwise Mode B Tahoe comparisons across the 16 Tier 3 contrasts, target metabolite SMILES exceeded Random SMILES in 8/16 contrasts, Mean Global in 7/16, Cell-Context Null in 12/16, and the Vorinostat oracle in 2/16, while beating Random SMILES, Mean Global, and Vorinostat simultaneously in 0/16 contrasts (Figure 1C). Off-diagonal Systema specificity margins (Viñas Torné et al. 2025) were likewise null in GSE198478 (Mode B Tahoe W-Spearman margin +0.035, MRR = 0.667, *p* = 0.4175) and GSE298547 6 h SCFAs (margin −0.027, MRR = 0.611, *p* = 0.7631), showing weak dose-related separation only in GSE200309 (margin +0.118, MRR = 0.570, uncorrected *p* = 0.0233). Under primary human enteroid inflammation in GSE312490 (Sami et al. 2026), urolithin A predictions correlated negatively with experiment in both uninflamed (−0.091) and NEC-inflamed (−0.134) enteroids and omitted all 18 curated barrier, aryl hydrocarbon receptor (AhR), and NF-κB sentinel genes (Prec@50 = 0.000).

### 3.2 Reference-Mechanism Oracle Probing and Primary Human Colon Organoid Grounding

To test whether Tier 3 failure reflected inability to emit an epithelial HDAC-inhibitory transcriptional signature or failure to trigger that signature from unseen SCFA structures, we evaluated an experimenter-selected fixed Vorinostat oracle prompt (5 µM) across all 16 Tier 3 contrasts (Figure 2A, Supplementary Table S3). Because Vorinostat was chosen using prior knowledge that butyrate and propionate act substantially as Class I HDAC inhibitors alongside G-protein-coupled receptor and metabolic pathways (Davie 2003; Waldecker et al. 2008; Fellows et al. 2018; Hinrichsen et al. 2021; Grouls et al. 2022; Eshleman et al. 2024), it serves as an upper-bound mechanistic probe rather than a zero-shot competitor. Across all 16 Tier 3 contrasts, the Vorinostat probe increased mean W-Spearman from −0.040 to +0.256 in Mode B Tahoe (uncorrected *p* = 0.0032) and from −0.033 to +0.243 in Mode A (*p* = 0.0018). Crucially, positive-correlation rescue segregated by mechanism. Across 10/10 butyrate (*n* = 7) and propionate (*n* = 3) contrasts, Vorinostat achieved positive concordance exceeding the cognate SCFA SMILES (Figure 2A). For butyrate (*n* = 7), mean SignAcc@50 increased from 0.524 to 0.754 (range 0.553–0.920) and mean W-Spearman rose from +0.059 to +0.501, reaching SignAcc@50 = 0.887 (W-Spearman +0.678 versus +0.210) in GSE200309 10 mM iPSC epithelium and SignAcc@50 = 0.920 (+0.667 versus +0.151) in Caco-2 16 h epithelium. For propionate (*n* = 3), mean SignAcc@50 rose from 0.460 to 0.656 (range 0.533–0.727) and mean W-Spearman increased from −0.075 to +0.355 (+0.497 versus −0.361 in HCT116 6 h propionate).

**Figure 2.**
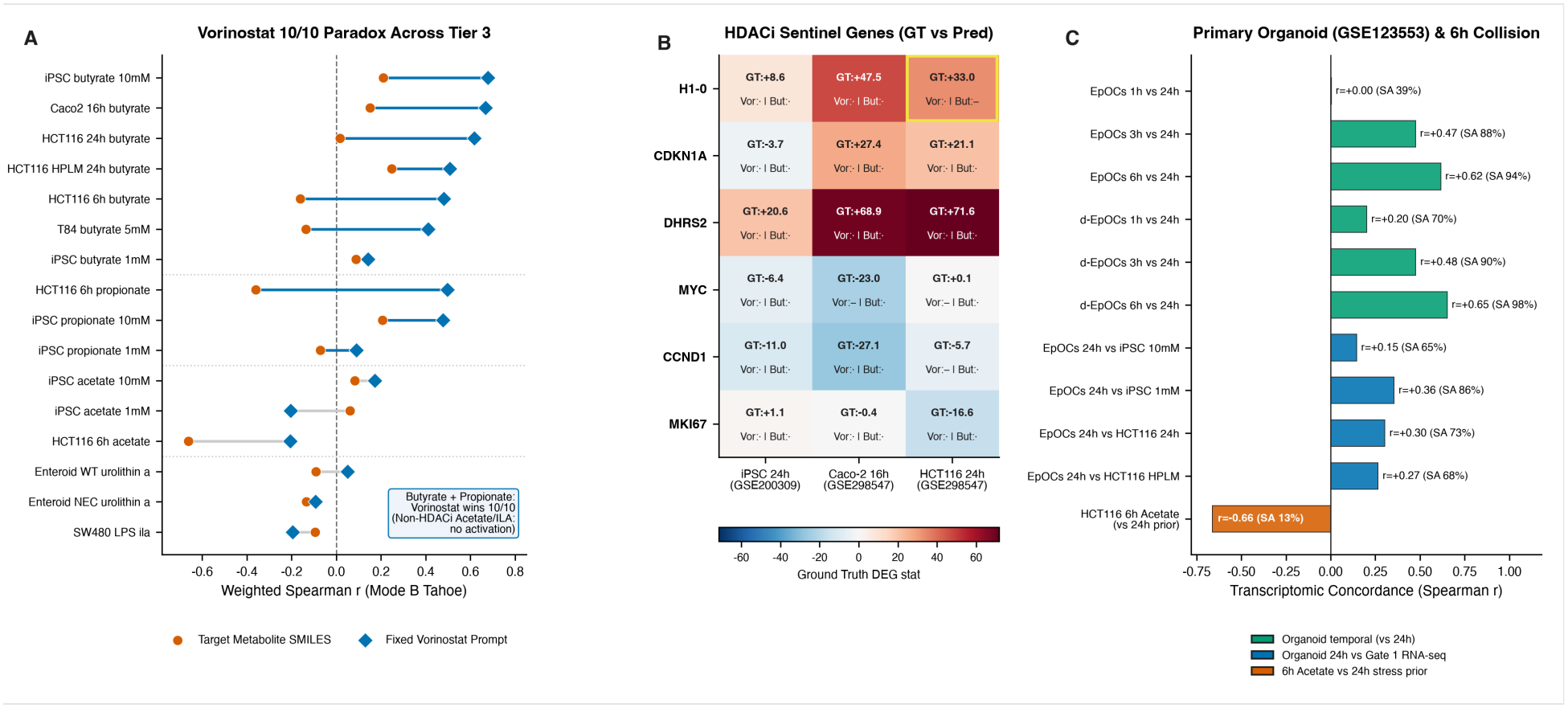
Reference-Mechanism Oracle Probing (Vorinostat 10/10 Rescue) and Primary Colon Organoid Temporal Grounding. •**Panel A (Vorinostat 10/10 Paradox Across Tier 3):** Paired dumbbell plot of W-Spearman (Mode B Tahoe) comparing cognate Target Metabolite SMILES (orange circles) against an experimenter-selected Fixed Vorinostat Prompt oracle probe (5 µM, blue diamonds) across all 16 Tier 3 contrasts, grouped into butyrate (*n* = 7), propionate (*n* = 3), acetate (*n* = 3), and ILA or urolithin A (*n* = 3). Blue segments connect contrasts where Vorinostat exceeded the target metabolite prompt— including positive-correlation rescue across 10/10 butyrate and propionate contrasts, two weak positive shifts in 10 mM iPSC acetate (+0.172) and WT enteroid urolithin A (+0.050), and two negative-versus-negative pairs (HCT116 6 h acetate −0.205 versus −0.661; NEC enteroid urolithin A −0.093 versus −0.134)—whereas grey segments mark non-HDACi contrasts where Vorinostat trailed the target prompt (1 mM iPSC acetate −0.205 versus +0.062; SW480 ILA −0.195 versus −0.095). •**Panel B (HDACi Sentinel Genes, Ground Truth vs Prediction):** Heatmap of ground-truth DESeq2 Wald statistics (color scale −70 to +70) overlaid with *R* = 5 consensus predicted signs (+, `-`, or . for unemitted) for Vorinostat (Vor) and Butyrate (But) across six canonical HDACi and cell-cycle sentinel genes (*H1-0, CDKN1A, DHRS2, MYC, CCND1, MKI67*) in iPSC 24 h (GSE200309), Caco-2 16 h (GSE298547), and HCT116 24 h (GSE298547). The yellow border highlights HCT116 24 h *H1-0* (ground-truth stat = +33.0), where butyrate SMILES emitted consensus downregulation (`-H1-0`). •**Panel C (Primary Organoid GSE123553 & 6 h Collision):** Transcriptomic concordance (Spearman *r* and top-200 directional sign agreement, SA %) in orthogonal primary human colon organoid microarrays (GSE123553; 4 healthy donors; 95 arrays; not model-inferred). Green bars show internal temporal correlation of 5 mM butyrate at 1 h, 3 h, and 6 h against 24 h in stem-like EpOCs (*r* = +0.003, SA 39.0%; +0.475, SA 87.5%; +0.616, SA 94.0%) and differentiated d-EpOCs (*r* = +0.202, SA 69.5%; +0.477, SA 89.5%; +0.652, SA 97.5%). Blue bars show representative cross-platform concordance between EpOCs 24 h (0.5 mM) and 24 h epithelial RNA-seq butyrate benchmarks (SA 65%–86% shown; full *n* = 16 24 h pair range 54.5%–94.5%). The vermillion bar shows strong negative correlation (W-Spearman = −0.661; SignAcc@50 = 12.7%) between HCT116 6 h acute acetate upregulation and CellGemma’s ribosomal-repression output.

Across the six non-HDACi Tier 3 contrasts (acetate *n* = 3, ILA *n* = 1, and urolithin A *n* = 2), mean W-Spearman remained negative for both target metabolite prompts (−0.139; SignAcc@50 = 0.411) and the Vorinostat probe (−0.079; SignAcc@50 = 0.462). Distinguishing positive-correlation rescue from raw pairwise differences clarified probe specificity across these six contrasts. Vorinostat produced weak positive W-Spearman exceeding the target prompt in only 2/6 non-HDACi contrasts (GSE200309 10 mM acetate: +0.172 versus +0.082; uninflamed WT enteroid urolithin A: +0.050 versus −0.091). Although raw Vorinostat W-Spearman exceeded target W-Spearman in 4/6 non-HDACi contrasts overall, two of those four comparisons were negative-versus-negative pairs in which neither prompt aligned positively with experiment (HCT116 6 h acetate: −0.205 versus −0.661; NEC-inflamed enteroid urolithin A: −0.093 versus −0.134), while Vorinostat trailed the target prompt in GSE200309 1 mM acetate (−0.205 versus +0.062) and SW480 ILA (−0.195 versus −0.095). Full-precision audit confirmed that the identical three-decimal Vorinostat scores in GSE200309 1 mM acetate and HCT116 6 h acetate reflect a true six-decimal rounding coincidence (−0.204762 and −0.205386 across three splits, respectively). At the sentinel-gene level (Figure 2B), wet-lab butyrate strongly induced canonical HDACi targets *H1-0* (DESeq2 stat = +8.6, +47.5, and +33.0 in iPSC 24 h, Caco-2 16 h, and HCT116 24 h) and *DHRS2* (+20.6, +68.9, and +71.6). Nevertheless, butyrate SMILES emitted consensus downregulation (`-H1-0`) in HCT116 24 h despite a positive global W-Spearman (+0.248 in HPLM).

Sub-Experiment 4d directly quantified how much of this Vorinostat oracle gain reflects HDACi-specific directionality versus a generic in-distribution oncology-drug prior by comparing Vorinostat (5 µM), Trametinib (1 µM), 5-Fluorouracil (5 µM), Target, and Random Decoy strictly side-by-side on the identical `split_0` Mode B Tahoe partition (Supplementary Table S7). Across the nine covered butyrate and propionate contrasts, Vorinostat achieved the highest mean concordance (W-Spearman = +0.377; SignAcc@50 = 0.687; positive in 7/9; exceeding Target in 9/9), outperforming Trametinib (+0.139; SignAcc@50 = 0.540; 7/9 positive; 7/9 > Target) in 7/9 contrasts and 5-Fluorouracil (+0.224; SignAcc@50 = 0.640; 7/9 positive; 7/9 > Target) in 6/9 contrasts—including 6/6 high-dose or strong-signal epithelial contrasts (GSE200309 10 mM butyrate: +0.672 versus +0.077 and +0.258; Caco-2 16 h: +0.665 versus +0.160 and −0.048; T84 5 mM: +0.395 versus −0.041 and −0.086; HCT116 6 h butyrate: +0.462 versus +0.273 and +0.189; HCT116 6 h propionate: +0.450 versus +0.310 and +0.190; HCT116 HPLM 24 h butyrate: +0.482 versus +0.360 and +0.240). Crucially, however, both non-HDACi oncology drugs still exceeded collapsed Target prompts (−0.057; SignAcc@50 = 0.478) and Random Decoy (−0.007; 0.471) in 7/9 butyrate/propionate contrasts despite near-zero active-gene overlap with Vorinostat (mean Jaccard = 0.064 for Trametinib and 0.065 for 5-Fluorouracil). Moreover, across the three covered non-HDACi acetate contrasts on `split_0`, 5-Fluorouracil produced non-specific positive alignment in 3/3 contrasts (mean W-Spearman = +0.340; SignAcc@50 = 0.693; +0.523 in 10 mM and +0.493 in 1 mM iPSC acetate; +0.004 in HCT116 6 h acetate), whereas both Vorinostat (−0.208; 0/3 positive) and Trametinib (−0.116; 0/3 positive) remained negative alongside Target (−0.259; 0/3 positive). On the shared-control Tier 1 Entinostat contrast (`split_0`), cognate Entinostat (+0.671; SignAcc@50 = 0.860) remained clearly above Vorinostat (+0.422; 0.880), Trametinib (+0.414; 0.660), and 5-Fluorouracil (+0.318; 0.700), confirming that potent in-distribution oncology drugs share a substantial cytostatic/antiproliferative directional baseline above which Vorinostat provides additional HDACi-specific epithelial enrichment.

Orthogonal donor-paired analysis of 95 primary human colon organoid microarrays from GSE123553 (*n* = 3–4 healthy donors per contrast) confirmed that this 3 h–24 h butyrate program is conserved in non-malignant human colonocytes (Ferrer-Picón et al. 2020) (Figure 2C). Under 5 mM sodium butyrate, 1 h responses were largely orthogonal to 24 h profiles (Spearman *r* = +0.003, Top-200 SignAcc = 0.390 in stem-like EpOCs; *r* = +0.202, Top-200 SignAcc = 0.695 in differentiated d-EpOCs). By 3 h and 6 h, strong *H1-0* induction (moderated *t* = +8.49 to +33.45), *CDKN1A* induction (*t* = +7.49 to +13.49), and *MYC*/*CCND1* repression (*t* = −4.77 to −31.58) aligned closely with 24 h profiles (3 h *r* = +0.475 and +0.477, Top-200 SignAcc = 0.875 and 0.895; 6 h *r* = +0.616 and +0.652, Top-200 SignAcc = 0.940 and 0.975), followed by 24 h *SLC16A1* downregulation (*t* = −10.45 and −14.11). Across the *n* = 16 cross-platform pairs comparing 24 h organoid contrasts (0.5 mM and 5 mM in EpOCs and d-EpOCs) against 24 h iPSC and HCT116 RNA-seq butyrate contrasts, top-200 directional sign agreement ranged from 54.5% to 94.5% (80.0%–94.5% in the 5 mM subset across HCT116 and 10 mM iPSC pairs; identical 54.5%–94.5% range across *n* = 20 and *n* = 24 pairs when adding Caco-2 16 h and T84 24 h; Supplementary Table S4). Conversely, 6 h non-HDACi acetate in HCT116 transiently upregulated metabolic and translational transcripts opposite to CellGemma’s 24 h ribosomal-repression output, yielding strong negative correlation (W-Spearman = −0.661; SignAcc@50 = 0.127, or 12.7%; Figure 2C). Together, these behavioral observations indicate chemical input decoupling: `google/cellgemma-e4b` achieves functional output recovery of an accurate epithelial HDACi-like signature when prompted with Vorinostat, yet fails to elicit that output from unseen SCFA SMILES strings.

### 3.3 Dose-Matched 5 µM Prompt Swaps, Tokenization Fragility, and Cohort-Divergent Prior Collapse

Figure 3 examines lexical versus structural prompt sensitivity and multi-seed repeat-consensus calibration across GSE200309 iPSC epithelium and Caco-2 16 h epithelium (*n* = 2 independent biological contrasts, 6 Split-Control cells). In strictly concentration-matched 5 µM pairwise comparisons—which avoid the 5,000/10,000 µM dose asymmetry of the reused Gate 1 BB cell—predictive accuracy tracked the `Drug SMILES:` string rather than the English `Drug name:` token sequence (Figure 3A). Pooled across the six matched cells at 5 µM, replacing Vorinostat SMILES with butyrate SMILES while keeping `Drug name:` fixed to Vorinostat (VV − VB) reduced SignAcc@50 by +0.290 (0.907 versus 0.617; +0.240 in GSE200309 and +0.340 in Caco-2) and reduced W-Spearman by +0.463 (+0.677 versus +0.214; +0.415 in GSE200309 and +0.510 in Caco-2). This substitution collapsed consensus active-gene overlap with VV to Jaccard = 0.046 while matching BB at Jaccard = 0.582. Conversely, replacing `Drug name:` Vorinostat with Butyric acid while holding Vorinostat SMILES constant at 5 µM (VV − BV) shifted SignAcc@50 by only +0.010 (0.907 versus 0.897) and W-Spearman by −0.007 (+0.677 versus +0.684; Jaccard = 0.522 with VV), although Pathway NES *r* decreased by +0.213 (+0.403 versus +0.191). Single-factor 5 µM probes corroborated this pattern: pairing `Drug name:` Unknown compound with Vorinostat SMILES outperformed `Drug name:` Vorinostat paired with Random Decoy SMILES by +0.333 on SignAcc@50 (0.863 versus 0.530) and +0.546 on W-Spearman (+0.625 versus +0.079).

**Figure 3.**
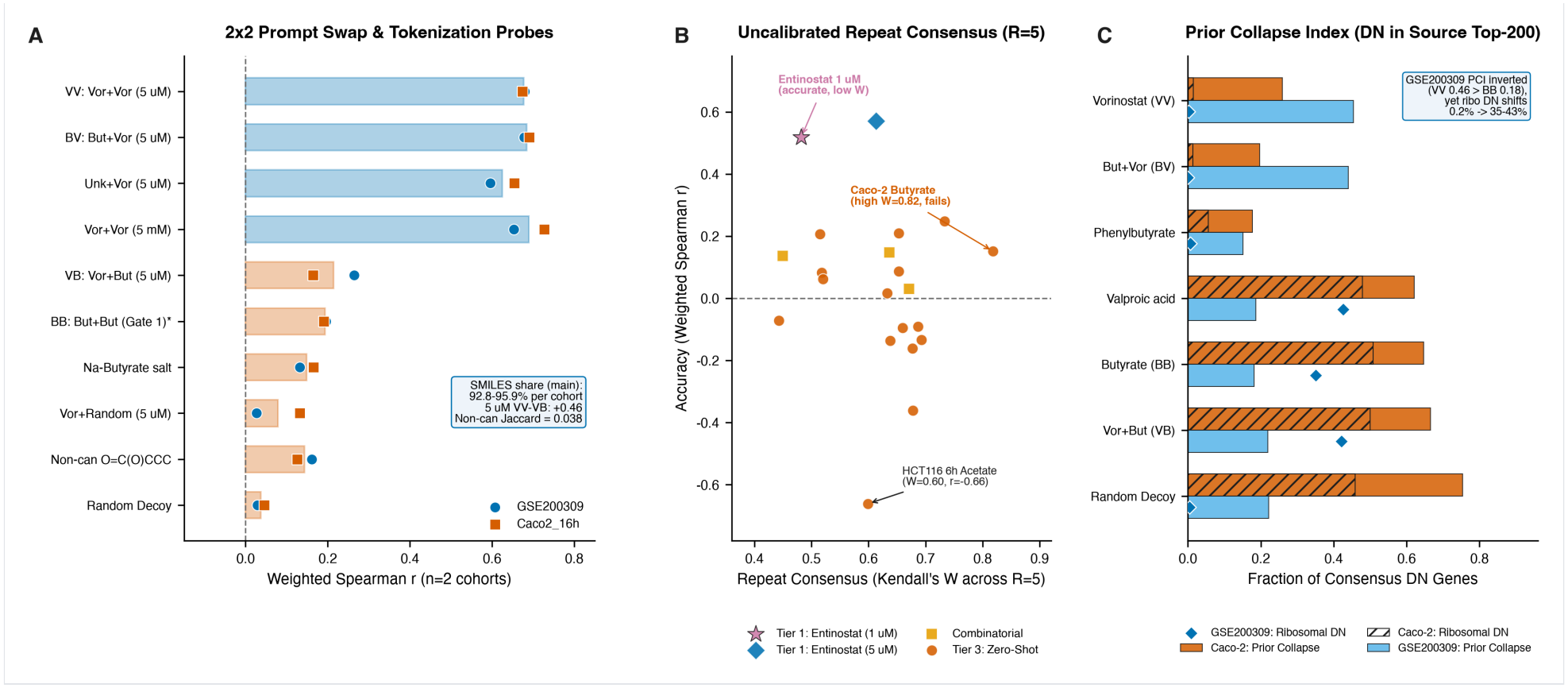
Lexical-versus-Structural Prompt Dissection, Repeat-Consensus Miscalibration, and Ribosomal Prior Collapse. •**Panel A (2×2 Prompt Swap & Tokenization Probes):** Mean W-Spearman across *n* = 2 independent epithelial cohorts (GSE200309 blue circles; Caco-2 16 h vermillion squares; 3 Split-Control cells per cohort, 6 cells total) for the `Drug name:` × `Drug SMILES:` swap arms—VV (Vor+Vor, 5 µM), BV (But+Vor, 5 µM), VB (Vor+But, 5 µM), and BB (But+But, reusing Gate 1 5,000/10,000 µM runs*)—alongside single-factor probes (Unk+Vor 5 µM, Vor+Vor 5 mM, Na-butyrate salt 5 mM, Vor+Random 5 µM, non-canonical `O=C(O)CCC` 5 mM, and Random Decoy 50 µM). Sky-blue bars indicate arms carrying Vorinostat SMILES (W-Spearman = +0.625 to +0.690); peach bars indicate arms lacking Vorinostat SMILES (+0.037 to +0.214). The inset summarizes cohort-level main-effect SMILES share (92.8%–95.9% on W-Spearman), the unconfounded 5 µM VV − VB difference (+0.463 pooled), and non-canonical `O=C(O)CCC` consensus overlap with canonical butyrate (Jaccard = 0.038). •**Panel B (Uncalibrated Repeat Consensus, *R* = 5):** Scatter plot of multi-seed repeat concordance (Kendall’s W across *R* = 5 seeds) versus predictive accuracy (W-Spearman in Mode B Tahoe) across all 21 initial benchmark contrasts (orange circles: Tier 3 zero-shot; yellow squares: combinatorial; blue diamond: Tier 1 Entinostat 5 µM, Kendall’s W = 0.613, W-Spearman = +0.570) plus wet-lab-matched Tier 1 Entinostat 1 µM (pink star: Kendall’s W = 0.482, W-Spearman = +0.518). Annotated Tier 3 outliers illustrate miscalibration in Caco-2 16 h butyrate (Kendall’s W = 0.818 across Mode B Tahoe splits; W-Spearman = +0.151) and HCT116 6 h acetate (Kendall’s W = 0.599; W-Spearman = −0.661). •**Panel C (Prior Collapse Index and Cytoplasmic Ribosomal Downregulation):** Fraction of consensus downregulated (DN) genes falling within `Source:` top-200 baseline genes across seven arms—Vorinostat (VV), But+Vor (BV), Sodium Phenylbutyrate, Valproic acid, Butyrate (BB), Vor+But (VB), and Random Decoy—in Caco-2 16 h (vermillion bars) and GSE200309 iPSC 24 h (sky-blue bars), overlaid with the cytoplasmic ribosomal (`RPL*` / `RPS*`) DN fraction in Caco-2 (black hatched bars) and GSE200309 (blue diamonds). Although raw `Source:` top-200 PCI is elevated in failed Caco-2 aliphatic/decoy arms (0.621–0.754 versus 0.259 in VV and 0.178 in failed Phenylbutyrate) but inverted in GSE200309 (VV 0.455 > BB 0.181; inset callout), the cytoplasmic ribosomal DN fraction consistently jumps in failed aliphatic carboxylic arms across both cohorts (GSE200309: 0.2% to 35.1%–42.5%; Caco-2: 1.5% to 45.8%–50.9%).

Descriptive 2×2 main-effect decompositions including the reused 5,000/10,000 µM BB cell (SignAcc@50 = 0.613; W-Spearman = +0.193) yielded concordant gene-level dominance while exposing pathway-level interaction effects (Supplementary Table S5). Within GSE200309 and Caco-2 individually, `Drug SMILES:` accounted for 93.4% (+0.237) and 99.0% (+0.337) of main-effect magnitude on SignAcc@50, or 91.0% and 97.1% when including the interaction term in the denominator. On W-Spearman, `Drug SMILES:` accounted for 92.8% (+0.449) and 95.9% (+0.505) of main-effect magnitude, corresponding to 81.4% and 94.1% interaction-inclusive shares. Pooling across cohorts yielded 98.6% main-only and 93.1% interaction-inclusive shares on W-Spearman because opposite-sign lexical name effects of +0.035 in GSE200309 and −0.021 in Caco-2 canceled, alongside 97.7% main-only and 95.6% interaction-inclusive shares on SignAcc@50. For Pathway NES *r*, however, the name-by-SMILES interaction (+0.275) nearly equaled the SMILES main effect (+0.287), lowering the pooled SMILES share from 79.2% (main-only) to 45.1% (interaction-inclusive) and confirming secondary lexical and dose modulation of pathway rankings. Raising Vorinostat’s prompt concentration to 5,000 µM preserved gene-level directional accuracy (SignAcc@50 = 0.897; W-Spearman = +0.690; Pathway NES *r* = +0.143), indicating that a 5,000 µM prompt concentration string alone does not disrupt a memorized drug signature. By contrast, Entinostat in HCT116 showed moderate transition-regime shifts between 1 µM and 5 µM (Mode B Tahoe Jaccard = 0.245, Mode A Jaccard = 0.195; Pathway NES *r* shifting from −0.105 to +0.386). Replacing canonical unseen butyrate SMILES (`CCCC(=O)O`) with the chemically identical non-canonical RDKit traversal `O=C(O)CCC` at 5,000 µM reduced consensus overlap with canonical butyrate to Jaccard = 0.038 (0.016 in GSE200309; 0.061 in Caco-2; W-Spearman = +0.143), showing pronounced SMILES string-order sensitivity for an unseen molecule.

Multi-seed stochastic repeat concordance (*R* = 5 Kendall’s W) failed to calibrate predictive accuracy across cohorts (Figure 3B). Across the 21 benchmark contrasts, inaccurate Tier 3 zero-shot runs exhibited higher mean Kendall’s W (0.632–0.640 in Mode A, SciPlex, and Tahoe; 0.568 in L1000) than accurate Tier 1 Entinostat (0.482–0.496 at 1 µM; 0.541–0.613 at 5 µM). For Caco-2 16 h butyrate (W-Spearman = +0.151), Kendall’s W reached 0.818 across the three Mode B Tahoe splits (0.809 across all 12 Gate 1 mode-by-split runs, and 0.828 across the three 2×2 BB anchor cells), while inverted HCT116 6 h acetate maintained Kendall’s W = 0.599 (Figure 3B). Cohort-stratified analysis of the Prior Collapse Index (PCI; fraction of consensus `–GENE` calls inside `Source:` top-200 baseline genes) and cytoplasmic ribosomal (`RPL*`/ `RPS*`) downregulation revealed both a striking baseline-dependent PCI divergence and a conserved ribosomal-repression shift (Figure 3C, Supplementary Table S5). In Caco-2 16 h epithelium, failed aliphatic carboxylic and decoy inputs (Random Decoy, VB Vor+But, BB Butyrate, and Valproic acid) exhibited elevated PCI values of 0.621–0.754 (0.754, 0.666, 0.647, and 0.621 arm means; 0.612–0.738 in single-split Mode B Tahoe splits 0–1, reaching 0.804 in split 2 Random Decoy) compared with 0.259 under Vorinostat (VV) and 0.197 under But+Vor (BV), although failed aromatic Sodium Phenylbutyrate also showed low PCI (0.178; ribosomal DN 0.056). In GSE200309 iPSC epithelium, however, raw `Source:` top-200 PCI was inverted: accurate Vorinostat (0.455) and But+Vor (0.440) drew a larger share of downregulated calls from the top-200 baseline list than failed Butyrate (0.181) or Valproic acid (0.186), demonstrating that raw PCI depends on which transcripts populate a cell model’s top-200 baseline. By contrast, cytoplasmic ribosomal `RPL*`/ `RPS*` fraction among downregulated predictions increased consistently in failed aliphatic carboxylic arms across both cohorts, rising from 0.2% (0.002) under Vorinostat to 35.1%–42.5% (0.351–0.425) across Butyrate, Vor+But, and Valproic acid in GSE200309, and from 1.5% (0.015) under Vorinostat to 45.8%–50.9% (0.458–0.509) across failed carboxylic/decoy arms in Caco-2 (Figure 3C).

### 3.4 Evaluating a Micromolar HTS Potency-Regime Hypothesis Across 13 Diagnostic Arms

Figure 4 and Table 2 examine predictive performance across 13 diagnostic arms (11 unique chemical structures) alongside direct audits of all four training corpora and literature-verified biochemical versus cellular HDAC inhibitory potencies. To avoid conflating distinct evaluation tasks, Figure 4A (dashed horizontal separator) and Table 2 separate the 11 arms scored against epithelial butyrate ground-truth DEGs in GSE200309 and Caco-2 (Part A: Butyrate-Proxy Evaluation) from the two Entinostat reference arms scored against Entinostat’s own ground-truth DEGs in HCT116 24 h (Part B: Self-Drug Reference). Within the butyrate-proxy task (Table 2A), four in-distribution hydroxamate HDAC inhibitors— Panobinostat (1 µM; W-Spearman = +0.730, SignAcc@50 = 0.897), Belinostat (1 µM; +0.725, 0.913), Vorinostat (5 µM; +0.677, 0.907), and Trichostatin A (1 µM; +0.638, 0.863)—strongly recovered the epithelial butyrate signature across both cohorts. By contrast, in-distribution carboxylic acid HDAC inhibitors Valproic acid (1,000 µM; +0.177, 0.593) and Sodium Phenylbutyrate (1,000 µM; +0.056, 0.557), as well as the in-distribution slow-binding Class I benzamide Tacedinaline (5 µM; −0.011, 0.487), remained near zero-shot Butyric acid (5000/10000 µM; +0.193, 0.613), Sodium butyrate (5,000 µM; +0.148, 0.577), Valeric acid (5,000 µM; +0.017, 0.500), and Random Decoy (50 µM; +0.037, 0.480). Notably, in-distribution Valproic acid converged onto the same ribosomal-repression output as unseen Butyric acid (consensus Jaccard = 0.474 versus 0.036 with Vorinostat). Separately, in the HCT116 self-drug reference task (Table 2B), Entinostat achieved W-Spearman = +0.570 (SignAcc@50 = 0.820) at 5 µM and +0.518 (0.787) at 1 µM. Because Entinostat and Tacedinaline were evaluated against different ground truths (self-drug DEGs in an L1000 core cell line versus cross-compound pan-HDAC butyrate DEGs in iPSC/Caco-2 epithelium), they are not directly comparable head-to-head.

**Figure 4.**
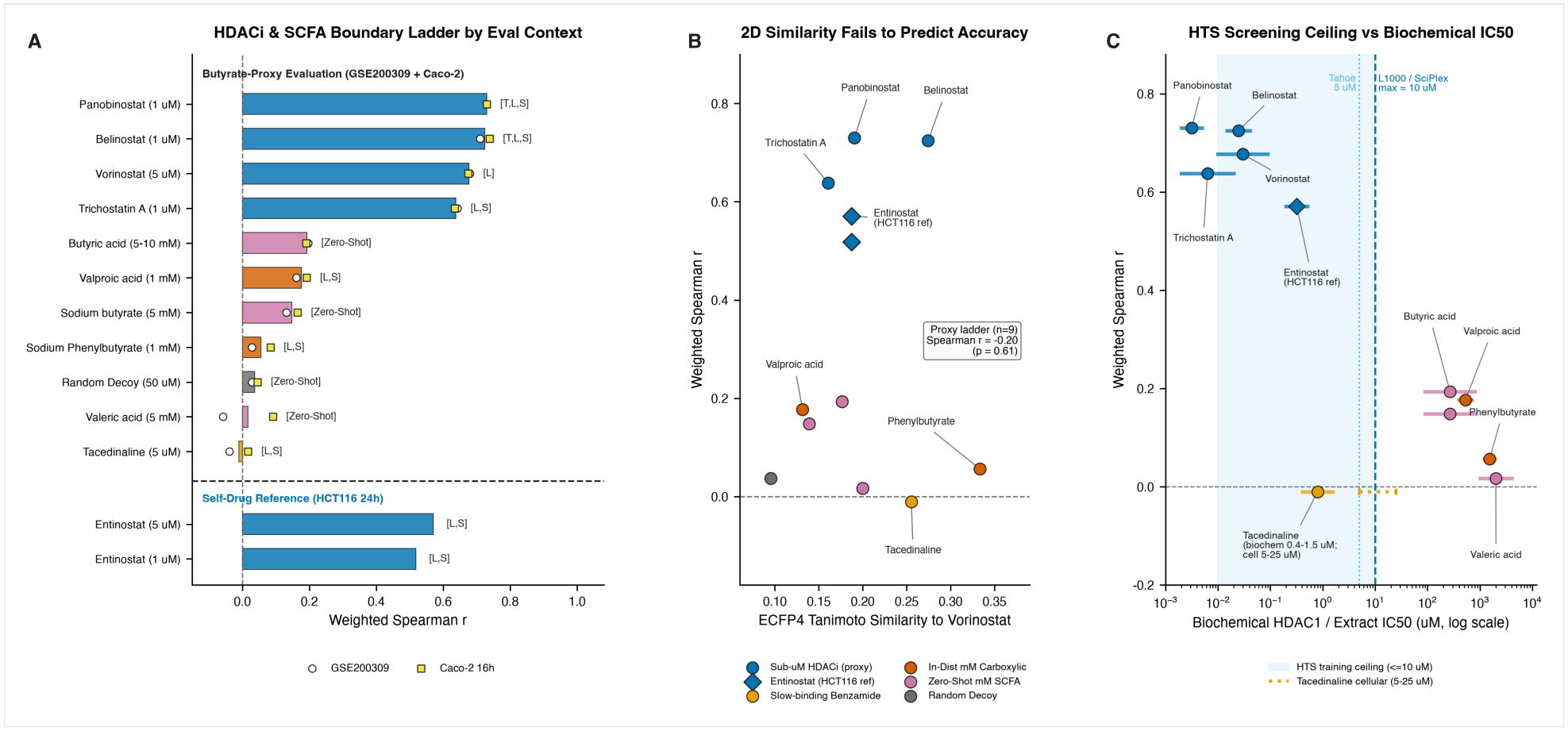
Training-Corpus Screening Ceiling, 2D Similarity Independence, and Separated HDAC Potency Regimes Across Evaluation Contexts. •**Panel A (HDACi & SCFA Boundary Ladder by Eval Context):** Ranked W-Spearman across 13 diagnostic arms (11 unique molecules), partitioned by a horizontal dashed separator into two distinct evaluation tasks: (top) Butyrate-Proxy Evaluation scored against epithelial butyrate ground-truth DEGs in GSE200309 (white circles) and Caco-2 16 h (yellow squares) across 11 arms, and (bottom) Self-Drug Reference scored against cognate Entinostat ground-truth DEGs in HCT116 24 h across 2 arms (5 µM and 1 µM). Bar colors indicate pharmacological group (blue: sub-micromolar potent HDACis; orange: slow-binding benzamide Tacedinaline; vermillion: in-distribution millimolar carboxylic HDACis; reddish-purple: zero-shot millimolar SCFAs; grey: inactive Random Decoy). Bracketed tags indicate direct compound presence in Tahoe-100M ([T]), LINCS L1000 ([L]), SciPlex 3 ([S]), or [Zero-Shot]. •**Panel B (2D Similarity Fails to Predict Accuracy):** ECFP4 Tanimoto structural similarity to Vorinostat versus W-Spearman across non-Vorinostat diagnostic arms (Vorinostat self-similarity of 1.0 omitted for horizontal scale). Across the *n* = 9 active proxy-ladder compounds evaluated on GSE200309 + Caco-2 (circles), 2D similarity to Vorinostat showed no positive correlation with accuracy (Spearman ρ = −0.200, *p* = 0.606); HCT116 self-drug reference Entinostat arms (0.188) are plotted separately as blue diamonds. •**Panel C (HTS Screening Ceiling vs Biochemical IC50):** Pharmacological regime plot comparing literature-verified cell-free biochemical HDAC1 or nuclear-extract IC_50_ ranges (µM, logarithmic scale; horizontal solid bars and geometric midpoints) against W-Spearman across 11 active arms (10 unique active structures; Random Decoy omitted; HCT116 self-drug reference Entinostat 5 µM shown as a blue diamond). The shaded blue region (≤10 µM) with vertical dotted (Tahoe-100M: 5 µM) and dashed (LINCS L1000 / SciPlex 3: 10 µM) lines denotes the empirical HTS concentration ceiling of `google/cellgemma-e4b` training corpora. For slow-binding benzamide Tacedinaline, the solid orange bar marks its biochemical HDAC1 IC_50_ (0.41–1.54 µM, inside the ≤10 µM biochemical window), whereas the dotted orange horizontal extension marks its whole-cell effective range (5– 25 µM), consistent with a potency-regime hypothesis that remains confounded with training-corpus membership.

**Table 2.**
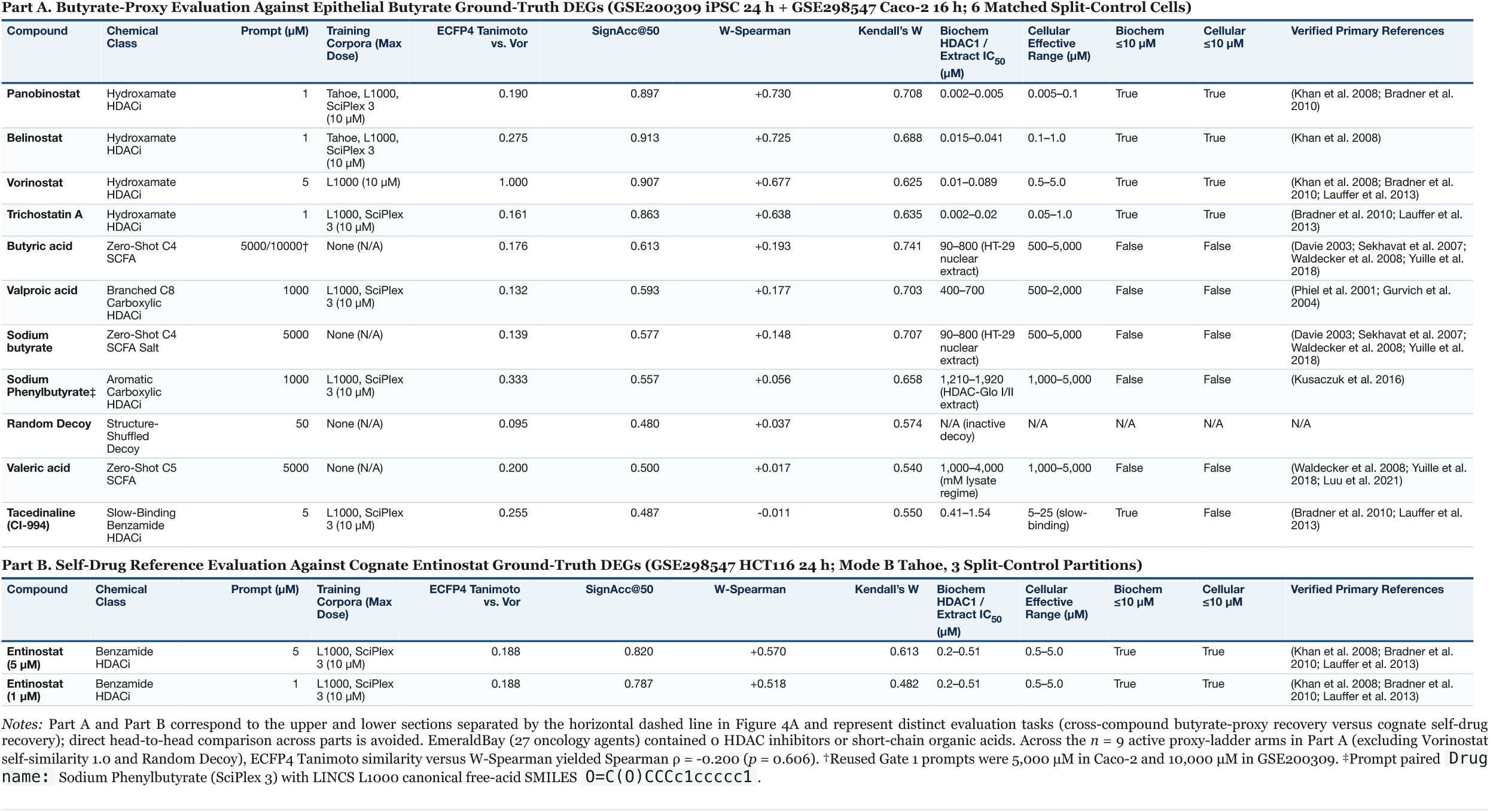
Direct Training-Corpus Audit, 2D Structural Similarity, and Separated Biochemical versus Cellular HDAC Potency Regimes Across 13 Diagnostic Arms (11 Unique Molecules).

Within the nine active compounds evaluated on the common GSE200309 + Caco-2 butyrate-proxy task (excluding Vorinostat self-similarity of 1.0, Random Decoy, and HCT116-evaluated Entinostat), 2D ECFP4 Tanimoto similarity to Vorinostat showed no positive association with W-Spearman (Spearman ρ = −0.200, *p* = 0.606; Figure 4B). Although *n* = 9 is underpowered for formal hypothesis refutation and ECFP4 fingerprints do not directly test 3D zinc-binding pharmacophores, compounds with the highest 2D similarity to Vorinostat—Sodium Phenylbutyrate (0.333) and Tacedinaline (0.255)—failed on the proxy task, whereas lower-similarity Trichostatin A (0.161) and Panobinostat (0.190) succeeded. Corpus presence alone was likewise insufficient: Vorinostat (+0.677) appears only in LINCS L1000, whereas Trichostatin A (+0.638), Valproic acid (+0.177), Sodium Phenylbutyrate (+0.056), and Tacedinaline (−0.011) all appear in both LINCS L1000 Touchstone and SciPlex 3 (24–56 wells; Table 2A).

Comparing literature-verified biochemical HDAC1/extract IC_50_ values and whole-cell effective concentrations against the empirical screening ceilings of Tahoe-100M (0.05–5 µM) (Zhang et al. 2026), SciPlex 3 (0.01–10 µM) (Srivatsan et al. 2020), and LINCS L1000 (primarily ∼0.04–10 µM) (Subramanian et al. 2017) was consistent with a training-dose potency-regime hypothesis, while revealing an instructive kinetic boundary case (Figure 4C, Table 2). All four successful proxy-task hydroxamates (biochemical HDAC1 IC_50_ = 0.002–0.089 µM; cellular effective range 0.005–5.0 µM) and HCT116 reference Entinostat (biochemical IC_50_ = 0.2–0.51 µM; cellular 0.5–5.0 µM) are biochemically and cellularly active well below 10 µM (Khan et al. 2008; Bradner et al. 2010; Lauffer et al. 2013). Conversely, Valproic acid (biochemical IC_50_ = 400–700 µM; cellular 500–2,000 µM) (Phiel et al. 2001; Gurvich et al. 2004) and Sodium Phenylbutyrate (HDAC-Glo I/II cell-extract IC_50_ = 1,210–1,920 µM; cellular 1,000–5,000 µM) (Kusaczuk et al. 2016) require concentrations two orders of magnitude above the 10 µM HTS screening cap, parallel to unseen butyrate (nuclear-extract IC_50_ = 90–800 µM; cellular 500–5,000 µM) (Davie 2003; Sekhavat et al. 2007; Waldecker et al. 2008; Yuille et al. 2018) and valerate (lysate regime 1,000–4,000 µM; cellular 1,000–5,000 µM) (Waldecker et al. 2008; Yuille et al. 2018; Luu et al. 2021). Transparently separating biochemical from cellular potency highlights Tacedinaline (CI-994): its equilibrium cell-free HDAC1 IC_50_ (0.41–1.54 µM) overlaps Entinostat below 10 µM (Biochem ≤10 µM = True), yet slow benzamide binding kinetics shift its whole-cell effective range to 5–25 µM over 24–48 h (Cellular ≤10 µM = False; dotted orange bar in Figure 4C) (Bradner et al. 2010; Lauffer et al. 2013), and Class I benzamides also may not fully phenocopy pan-HDAC butyrate responses at 16–24 h. Because all successful arms in Table 2 are both sub-micromolar and present in training corpora—without an unseen nanomolar HDACi arm, a micromolar-prompted short-chain acid arm, or direct re-analysis of raw L1000/SciPlex valproate and phenylbutyrate profiles—potency regime and corpus memorization remain empirically confounded.

## 4. Discussion

### 4.1 The High-Throughput Screening Potency-Regime Hypothesis Refutes Simple Domain Mismatch

A superficial interpretation of Tier 3 zero-shot collapse (SignAcc@50 = 0.468–0.472; W-Spearman = −0.024 to −0.040) might attribute failure solely to biological domain mismatch between oncology drug screens and gut microbial metabolites. Our 13-arm diagnostic ladder directly refutes that explanation: valproic acid (W-Spearman = +0.177, SignAcc@50 = 0.593) and sodium phenylbutyrate (+0.056, 0.557) are established clinical carboxylic HDAC inhibitors present in both LINCS L1000 Touchstone (profiled up to 10 µM) and SciPlex 3 (56 and 24 hashed wells, respectively, up to 10 µM) (Subramanian et al. 2017; Srivatsan et al. 2020), yet both collapsed alongside unseen butyric acid (+0.193), sodium butyrate (+0.148), and valeric acid (+0.017). Furthermore, in-distribution valproic acid converged onto nearly the same consensus ribosomal-repression gene set as unseen butyric acid (Jaccard = 0.474, compared with 0.036 against Vorinostat). Auditing Tahoe-100M (0.05–5 µM) (Zhang et al. 2026), LINCS L1000 (∼0.04– 10 µM) (Subramanian et al. 2017), and SciPlex 3 (0.01–10 µM) (Srivatsan et al. 2020) demonstrates that nominal compound presence in training metadata does not ensure informative transcriptional supervision (Lin et al. 2026). Industrial HTS platforms cap screening doses at 5–10 µM to avoid non-specific cytotoxicity and solvent artifacts. Potent hydroxamates—Panobinostat, Belinostat, Vorinostat, and Trichostatin A (cell-free HDAC1 IC_50_ = 0.002–0.089 µM; cellular effective range 0.005–5.0 µM)—as well as HCT116 self-reference Entinostat (HDAC1 IC_50_ = 0.2–0.51 µM; cellular 0.5–5.0 µM) inhibit Class I HDACs well below 10 µM (Khan et al. 2008; Bradner et al. 2010; Lauffer et al. 2013). Conversely, low-affinity carboxylic acids such as valproate (IC_50_ = 400–700 µM; cellular 500–2,000 µM) (Phiel et al. 2001; Gurvich et al. 2004), phenylbutyrate (extract IC_50_ = 1,210–1,920 µM; cellular 1,000–5,000 µM) (Kusaczuk et al. 2016), and butyrate (nuclear-extract IC_50_ = 90–800 µM; cellular 500–5,000 µM) (Davie 2003; Sekhavat et al. 2007; Waldecker et al. 2008; Yuille et al. 2018) require millimolar concentrations two orders of magnitude above the HTS cap. Tacedinaline (CI-994; W-Spearman = −0.011 at 5 µM) highlights an instructive kinetic boundary: although its equilibrium cell-free HDAC1 IC_50_ (0.41–1.54 µM) lies below 10 µM, slow benzamide binding shifts its whole-cell effective range to 5–25 µM over 24–48 h (Bradner et al. 2010; Lauffer et al. 2013), and Class I-selective benzamides may not fully phenocopy pan-HDAC butyrate responses at 16–24 h. Because every successful proxy arm was both sub-micromolar and present in training corpora, potency regime and compound-lookup memorization remain empirically confounded until unseen nanomolar HDAC inhibitors and raw L1000 and SciPlex carboxylic-acid wells are directly evaluated.

### 4.2 Chemical Input Decoupling, Functional Output Recovery, and Subword SMILES Fragility

Combining our experimenter-selected 5 µM Vorinostat oracle probe with dose-matched 5 µM prompt swaps isolates a sharp decoupling between CellGemma’s transcriptional output capacity and its subword SMILES input conditioning. Across 10/10 epithelial butyrate and propionate contrasts, substituting the Vorinostat oracle prompt recovered strong positive concordance with experimental SCFA signatures, raising mean W-Spearman from +0.059 to +0.501 on butyrate (mean SignAcc@50 = 0.754) and from −0.075 to +0.355 on propionate (mean SignAcc@50 = 0.656). By contrast, across the six non-HDACi Tier 3 contrasts, Vorinostat yielded negative mean concordance (W-Spearman = −0.079; SignAcc@50 = 0.462) and produced weak positive correlations exceeding the target metabolite prompt in only 2/6 contrasts (+0.172 in 10 mM iPSC acetate and +0.050 in WT enteroid urolithin A). Sub-Experiment 4d sharpens this interpretation: strictly paired on `split_0` across nine covered butyrate and propionate contrasts, Vorinostat (+0.377; SignAcc@50 = 0.687) outperformed 4/4-corpus non-HDACi negative controls Trametinib (+0.139; 0.540; Vorinostat higher in 7/9) and 5-Fluorouracil (+0.224; 0.640; Vorinostat higher in 6/9, including 6/6 strong epithelial contrasts) while remaining negative on non-HDACi acetate (−0.208 versus +0.340 for 5-Fluorouracil), confirming genuine HDACi-specific enrichment. At the same time, the non-trivial positive concordance of Trametinib and 5-Fluorouracil over collapsed Target prompts (7/9 contrasts despite active-gene Jaccard = 0.064–0.065 with Vorinostat) exposes a substantial generic cytostatic/antiproliferative oncology-drug prior that would be misattributed to target specificity without potent non-target controls. Because no hidden-state probes or weight attributions were evaluated, this behavioral rescue demonstrates HDACi-enriched functional output recovery above a shared cytostatic prior rather than internal mechanistic comprehension of SCFA biology. Dose-matched 5 µM cross-swaps across GSE200309 iPSC and Caco-2 epithelium further show that output recovery tracks the BPE-tokenized `Drug SMILES:` field rather than `Drug name:` or millimolar dose strings: replacing Vorinostat SMILES with butyrate SMILES at 5 µM (VV − VB) lowered pooled W-Spearman by 0.463 (+0.677 to +0.214; SignAcc@50 drop of 0.290; Jaccard = 0.046 with Vorinostat), whereas replacing `Drug name:` Vorinostat with Butyric acid (VV − BV) shifted W-Spearman by only −0.007 (+0.677 to +0.684), and prompting Vorinostat at 5,000 µM preserved accuracy (W-Spearman = +0.690). Moreover, permuting unseen canonical butyrate (`CCCC(=O)O`) into the chemically identical non-canonical traversal `O=C(O)CCC` collapsed consensus active-gene overlap to Jaccard = 0.038 overall (0.016 in GSE200309 and 0.061 in Caco-2), exposing severe tokenization fragility when character-level BPE encoders process unmemorized aliphatic structures without molecular-graph invariance. Orthogonal donor-paired grounding across 95 non-inferred primary human colon organoid microarrays (GSE123553) confirmed that the 3 h–24 h *H1-0* and *CDKN1A* induction and *MYC*/*CCND1* repression trajectory is conserved in non-malignant human colonocytes (Ferrer-Picón et al. 2020), contextualizing the model’s inverted `-H1-0` call under butyrate SMILES in HCT116 cells. Detecting this chemical input decoupling and bile-acid Random SMILES failure during our pre-specified benchmark prevented premature execution of a planned 51,000-inference IBD scRNA-seq postbiotic atlas across inflammatory and stricturing mucosal niches (Vancamelbeke et al. 2019; Trapecar et al. 2020; Parada-Venegas et al. 2025; Koplev et al. 2026).

### 4.3 Evaluation and Calibration Traps: Repeat Concordance, Baseline-Dependent PCI, and Unsigned DE Metrics

Our results also identify three generalizable evaluation traps in chemical perturbation benchmarking. First, multi-seed stochastic repeat concordance (*R* = 5 Kendall’s W), while effective at reducing single-seed sampling noise (Mane 2026), is miscalibrated as an epistemic confidence metric: failed Tier 3 contrasts averaged higher Kendall’s W (0.632–0.640 in Mode A, SciPlex, and Tahoe) than accurate Tier 1 Entinostat (0.482–0.496 at 1 µM; 0.541–0.613 at 5 µM), reaching 0.818 on failed Caco-2 16 h butyrate (W-Spearman = +0.151). Second, high repeat agreement on failed aliphatic carboxylic prompts reflects deterministic convergence onto cytoplasmic ribosomal (`RPL*`/ `RPS*`) downregulation, which surged from 0.2% under Vorinostat to 35.1%–42.5% across failed aliphatic carboxylic arms in GSE200309 and from 1.5% to 45.8%–50.9% across failed carboxylic and decoy arms in Caco-2, strongly inverting acute 6 h metabolic and translational upregulation in HCT116 acetate (W-Spearman = −0.661). Comparing cohorts further revealed that our raw `Source:` top-200 Prior Collapse Index depends strongly on baseline transcript composition—rising in failed Caco-2 aliphatic and decoy arms (0.621–0.754 versus 0.259 in Vorinostat, though remaining 0.178 in failed Caco-2 Sodium Phenylbutyrate) yet inverting in GSE200309 iPSC epithelium (Vorinostat 0.455 versus Butyrate 0.181)—demonstrating that ribosomal gene-family suppression provides a more portable prior-collapse diagnostic than raw top-200 baseline overlap. Third, under sparse 512-token generation, tie-leaking AUROC and unsigned DE magnitude metrics (Prec@50, Fisher OR@50, and Vocab AUROC) can reward high-expression bias or sign-inverted predictions—such as HCT116 6 h acetate yielding Fisher OR@50 = 2.76 despite W-Spearman = −0.661 (Ahlmann-Eltze et al. 2025; Kendiukhov 2026)—making disjoint Split-Control partitioning (*C*_in_ ∩ *C*_eval_ = ∅) (Nicol et al. 2026; Zhou et al. 2026), analytical tie-averaged AUPRC, and signed directional metrics indispensable benchmark safeguards.

### 4.4 Limitations

Several experimental and statistical constraints qualify our conclusions. First, this study evaluates a single model (`google/cellgemma-e4b`), so findings should not be generalized to other chemical perturbation architectures without direct testing. Second, Sub-Experiments 4a–4d were designed post hoc after observing initial benchmark failure; 4a–4b were evaluated across six Split-Control cells derived from *n* = 2 biological contrasts (GSE200309 iPSC epithelium and Caco-2). In the 2×2 swap, cell BB reused 5,000/10,000 µM benchmark prompts rather than a 5 µM butyric acid prompt, leaving BB confounded by dose; consequently, only the 5 µM pairwise contrasts (VV − VB, VV − BV, Unknown+Vor minus Vor+Decoy) provide dose-matched comparisons, and a 5 µM butyrate-SMILES + butyric-acid-name run remains an important untested control. Third, while Sub-Experiment 4d added two 4/4-corpus potent non-HDACi oncology controls (Trametinib 1 µM and 5-Fluorouracil 5 µM), adhering to the 500-prompt diagnostic budget restricted 4d to five `control_group_key`-deduplicated `split_0` Mode B Tahoe slots covering 9/10 butyrate/propionate and 3/6 non-HDACi contrasts, omitting `GSE298547__HCT116_24h_butyrate`, the three non-acetate ILA/urolithin A contrasts, and multi-split replication (`split_1` – `split_2`). Fourth, standalone Tier 1 evaluation rested on *n* = 1 synthetic drug contrast in an L1000 core line (Entinostat in HCT116), standalone Tier 2 and standalone in-distribution metabolites had *n* = 0 contrasts, and Tier 3 paired permutation *p*-values (*n* = 16 contrasts across 5 cohorts) were not adjusted for within-cohort correlation or multiplicity. Fifth, non-canonical SMILES permutation (`O=C(O)CCC`) was tested only on unseen butyrate rather than memorized drugs, Sodium Phenylbutyrate paired a SciPlex 3 salt name with L1000 free-acid SMILES, decoding was limited to `max_new_tokens = 512` at temperature 0.7 without greedy or 2,048-token sensitivity runs, input-variance baselines fell back to expression mean in the 16/21 contrasts with |*C*_in_| = 1, and malignant Caco-2 cells exhibit Warburg-shifted butyrate metabolism compared with primary colonocytes (Donohoe et al. 2012; Grouls et al. 2022).

## 5. Conclusion and Future Directions

Benchmarking `google/cellgemma-e4b` across 2,560 GPU inferences on six open human RNA-seq cohorts, complemented by non-inferred temporal grounding across 95 primary human colon organoid microarrays, establishes that zero-shot failure on gut microbial metabolites (SignAcc@50 = 0.468–0.472; W-Spearman = −0.024 to −0.040; 0/16 simultaneous baseline wins) reflects generalizable chemical-conditioning and screening-regime limits rather than trivial biological domain mismatch. First, in-distribution carboxylic HDAC inhibitors present in LINCS L1000 and SciPlex 3 (valproic acid, W-Spearman = +0.177; sodium phenylbutyrate, +0.056) collapsed alongside unseen SCFAs, consistent with a ≤10 µM HTS potency-regime hypothesis that remains confounded with training-corpus memorization. Second, an experimenter-selected Vorinostat oracle probe achieved HDACi-enriched functional output recovery across 10/10 butyrate and propionate contrasts (mean W-Spearman = +0.501 and +0.355), outperforming 4/4-corpus non-HDACi negative controls on matched `split_0` contrasts (n = 9; Vorinostat +0.377 versus Trametinib +0.139 and 5-Fluorouracil +0.224) while exposing a non-trivial generic cytostatic oncology-drug baseline (`+0.340` for 5-Fluorouracil on non-HDACi acetate), whereas subword-tokenized `Drug SMILES:` inputs failed to trigger the HDACi program, with 5 µM butyrate SMILES substitution reducing W-Spearman by 0.463 and non-canonical `O=C(O)CCC` traversal collapsing active-gene overlap to Jaccard = 0.016 and 0.061 across cohorts. Third, multi-seed repeat concordance (Kendall’s W) was miscalibrated—peaking at 0.818 on failed Caco-2 butyrate versus 0.482–0.613 on accurate Entinostat—while masking conserved cytoplasmic ribosomal (`RPL*` / `RPS*`) downregulation (35.1%–42.5% in iPSC and 45.8%–50.9% in Caco-2 despite cohort-inverted raw top-200 baseline collapse), and unsigned DE metrics rewarded sign-inverted predictions.

Consequently, rigorous evaluation of chemical perturbation foundation models needs to pair disjoint Split-Control partitioning and stereoisomer-aware leakage audits with mechanistically matched potency-ladder probes, canonical-versus-non-canonical SMILES invariance tests, potent non-target in-distribution drug controls, signed directional metrics, and ribosomal prior-collapse diagnostics. Dissociating screening-concentration ceilings from lookup memorization also requires testing unseen nanomolar inhibitors alongside direct signal-to-noise audits of raw millimolar carboxylic-acid training wells. In the longer term, expanding primary organoid perturbation screens and domain-adapted models beyond the 10 µM oncology screening ceiling to physiological micromolar-to-millimolar concentrations remains an important direction for host–microbial systems biology.

## Overview of Supplementary Tables

- **Supplementary Table S1:** Complete 20-metabolite plus synthetic-control RDKit canonical SMILES, 27-character InChIKey, 14-character planar connectivity hash, four-corpus overlap classifications (Tahoe-100M, EmeraldBay, LINCS L1000, and SciPlex 3), and nearest-neighbor ECFP4 Tanimoto similarities across all 13 Tier 3 metabolites.
- **Supplementary Table S2:** Per-contrast Split-Control performance metrics across all 21 RNA-seq contrasts and four calibration modes (SignAcc@20/50/100 with `n_eval_top50` denominators, W-Spearman, unsigned Prec@50, Fisher OR@50, Vocab AUROC, tie-invariant Tie-Avg AUPRC, Pathway NES *r*, active-set Jaccard, Kendall’s W, Systema off-diagonal specificity margins, and 16/21 input-variance fallback flags).
- **Supplementary Table S3:** Complete 16-contrast Tier 3 breakdown comparing cognate metabolite prompts against the fixed 5 µM Vorinostat oracle probe, Random SMILES, Mean Global, and Cell-Context Null (including six-decimal verification of −0.204762 and −0.205386 across acetate contrasts), plus sentinel-gene ground-truth DESeq2 statistics and consensus predicted signs (*H1-0, CDKN1A, DHRS2, MYC, CCND1, MKI67*).
- **Supplementary Table S4:** Donor-paired moderated-*t* differential expression, 12-pathway trajectories, internal 1 h–24 h temporal correlations, and reconciled cross-platform concordance matrices between primary human colon organoids (GSE123553) and RNA-seq benchmarks across all pair definitions (*n* = 16 main-text 24 h organoid × 24 h iPSC/HCT116 butyrate pairs; *n* = 20 adding Caco-2 16 h; *n* = 24 adding T84 24 h; *n* = 64 across eight 5 mM organoid timepoints × eight butyrate/HDACi RNA-seq contrasts; *n* = 80 across ten organoid contrasts × eight standalone HDACi contrasts; and *n* = 240 full 16 × 15 concordance matrix).
- **Supplementary Table S5:** Cohort- and mode-stratified 2×2 decompositions (reporting both main-effect-only and interaction-inclusive SMILES shares alongside *n* = 1–2 independent biological contrast counts), unconfounded 5 µM pairwise differences (VV − VB, VV − BV, Unknown+Vor minus Vor+Decoy), single-factor tokenization probes, and arm-level Prior Collapse Index and cytoplasmic ribosomal (`RPL*` / `RPS*`) downregulated fractions across GSE200309 and Caco-2.
- **Supplementary Table S6:** Complete 13-arm (11-molecule) potency-regime audit table with explicit data dictionary covering training-corpus record/well counts, ECFP4 Tanimoto similarities to Vorinostat and nearest Tahoe-100M neighbors, separated biochemical HDAC1/extract IC_50_ and cellular effective ranges, boolean ≤10 µM flags, and verified PMID/DOI provenance.
- **Supplementary Table S7 (** `table_negctrl_4d.csv` ): Strict side-by-side `split_0` Mode B Tahoe evaluation of 4/4-corpus non-HDACi anticancer negative controls (Trametinib 1 µM, 5-Fluorouracil 5 µM) against Vorinostat (5 µM), Target, and Random Decoy across all 15 covered contrasts (9/10 butyrate/propionate, 3/6 non-HDACi acetate, 2 T84 bile-acid combinatorial, and Tier 1 Entinostat).

## Pre-Registration, Data, and Code Availability

- **Protocol Pre-Specification and Post-Hoc Deviations:** The three-tier chemical leakage classification, disjoint Split-Control partitioning (*C*_in_ ∩ *C*_eval_ = ∅), 2,060-inference benchmark scope, and stage-gate stopping criteria for cancelling a planned 51,000-inference IBD scRNA-seq atlas were pre-specified in timestamped Git-tracked planning documents prior to GPU execution and audited via an internal separate-session LLM protocol check; no external public registry (such as OSF) was used. Two protocol updates were introduced after initial benchmark inspection and are explicitly designated as post-Gate-1 modifications: (i) replacement of row-order-sensitive DE AUROC with analytical tie-invariant Tie-Avg AUPRC and unsigned/signed metric separation (§2.4), and (ii) all 500 diagnostic inferences in Sub-Experiments 4a–4d (§2.5, §3.2–3.4).
- **Source Code and Reproducibility Parameters:** All preprocessing, RDKit chemical standardization (`rdkit >= 2023.9`), Split-Control partitioning, PyDESeq2 (`pydeseq2 >= 0.4.12`) and moderated-*t* evaluation, prompt generation, figure rendering, and 80 automated `pytest` unit and regression tests are openly available on GitHub at https://github.com/hakubishin014/cellgemma-postbiotic-benchmark (Zenodo Software DOI to be minted upon GitHub v1.0.0 release archival). Model inference used open weights for `google/cellgemma-e4b` at Hugging Face commit revision `6212145e0131d3744171739ea5232afc6aaa7c76` (Apache-2.0 license, base architecture `google/gemma-4-E4B-it`).
- **Public Deposition of All 2**,**560 Inference Outputs and Benchmark Data:** All 2,560 raw CellGemma inference JSONL records (2,060 initial benchmark + 500 diagnostic runs across *R* = 5 random seeds), Split-Control prompt manifests, per-contrast evaluation CSVs, and figure source-data tables are permanently deposited for unrestricted download on Zenodo under Dataset DOI 10.5281/zenodo.25081809. All analyzed human transcriptomic datasets are publicly available without access restrictions in NCBI GEO under accessions GSE200309, GSE298547, GSE198478, GSE312490, GSE228409, GSE135428, and GSE123553; donor consent and institutional ethics approvals for primary human organoids and clinical tissues were obtained and reported by the respective originating studies (Ferrer-Picón et al. 2020; Trapecar et al. 2020; Sami et al. 2026).

## Author Contributions

Conceptualization: S.K., S.N.; Methodology: S.K.; Software and automated validation testing: S.K.; Formal analysis and statistical methodology: S.K.; Investigation: S.K.; Data curation and chemical overlap auditing: S.K.; Visualization: S.K.; Writing – original draft: S.K.; Writing – review & editing: S.K., S.N.; Supervision and project administration: S.N. All authors read and approved the final manuscript.

## Use of Artificial Intelligence and Large Language Models Disclosure

In accordance with bioRxiv and International Committee of Medical Journal Editors (ICMJE) transparency guidelines, the authors disclose that agentic large language model research tools (Google Antigravity powered by Gemini models, and Claude for adversarial pre-submission peer-review simulation) were used to assist with pipeline code implementation, automated unit-test generation, internal protocol auditing, programmatic NCBI and Europe PMC bibliographic verification, and manuscript prose editing. All statistical computations, numerical values, and bibliographic identifiers were deterministically generated from executed Python scripts and verified against frozen evaluation CSVs and live public databases; the human authors audited and take full responsibility for the integrity and accuracy of the manuscript.

## Acknowledgments

This open-data diagnostic benchmark relied on publicly deposited human transcriptomic datasets from NCBI GEO and open model weights for `google/cellgemma-e4b`. The authors thank the investigators and tissue donors who generated and shared the primary organoid, intestinal epithelial, microphysiological, and pharmacogenomic datasets analyzed in this work.

